# The influence of biotic and abiotic drivers on the disease ecology of a dual-pathogen system in Callery Pear

**DOI:** 10.64898/2026.12.29.777310

**Authors:** Kai U. Wu, Dominique Holtappels, Elijah Mehlferber, Dana Z. Jian, Serey Nouth, Tristan A. Caro, Britt Koskella

## Abstract

*Erwinia amylovora* is an economically important and devastating pathogen infecting many key agricultural crops such as apple and pear and causes the disease fire blight. The ecology of this pathogen has typically been explored in agricultural settings and in the absence of any co-circulating pathogens or naturally occurring commensal bacteria. In this study we focus on the natural infection dynamics of fire blight (*E. amylovora*) and blossom blight (*Pseudomonas syringae* pv*. syringae*) in urban Callery pear (*Pyrus calleryana*) trees. This system provides a tractable model to explore when and how these two pathogens co-occur and cause visible disease on the same host over multiple years in the absence of disease control interventions. We observed recurrent episodes of blossom blight and fire blight symptoms within the same tree population across several flowering seasons, which offered a unique opportunity to (i) quantify pathogen abundance and co-occurrence in the field, (ii) link those patterns to abiotic drivers, and (iii) test hypothesized mechanisms, including priority effects and microbiome-mediated protection, on disease. By combining observational data and pathogen quantification through time with experimental validation, we show that disease dynamics in this system are primarily structured by niche partitioning and temporal succession, with pathogen-pathogen and microbiome interactions emerging only with specific environmental and temporal conditions. Our findings demonstrate how pathogens sharing the same host can do so without impacting one another as a result of niche differentiation, and also highlight the importance of integrating environmental drivers, microbiome community assembly processes, and multi-pathogen interactions to understand disease in natural systems.

## Introduction

Most free-living animal and plant hosts are simultaneously exposed to and infected by multiple pathogen species (Dobson et al., 2008, Seabloom et al., 2009, Susi et al., 2015). Rather than interacting with a single pathogen in isolation, hosts experience a shifting assemblage of microbes that includes acute and chronic pathogens, latent infections, opportunistic pathogens, and resident commensals (Corbett et al., 2003, Roberts & Darveau 2015). Interactions among microbial taxa can span from synergism (where the presence of one or more taxa facilitates pathogen establishment and/or amplifies disease; e.g. Brouwer et al. 2023) to antagonism (where microbial competition can reduce pathogen densities and/or disease outcome; e.g. Jonkers et al. 2012). These co-infections have been shown to fundamentally alter transmission (Tollenaere et al. 2016, McLeish et al. 2019), disease outcomes (Bellah et al. 2023), and pathogen evolution (Alizon and van Baalen 2008, Abdullah et al. 2017), and ultimately can make predicting the spread of disease very challenging. Despite the ubiquity and importance of interactions among pathogens, studies focusing on the ecological drivers of these interactions remain underrepresented, especially in natural systems.

Disease outcome in plant and animal systems is traditionally framed by the “disease triangle,” which emphasizes that infection requires a susceptible host, a virulent pathogen, and a conducive environment (Stevens, 1960). However, in a multi-pathogen context, this model is increasingly viewed as a “health triangle” (Leveau 2024), where the host’s status is not a binary of health versus disease, but a continuous state resulting from the host, the environment, and the entire associated microbial community (Borer et al. 2013, Seabloom et al. 2015). This integrative framework conceptualizes the “pathobiome” (Vayssier-Taussat et al. 2014, Bass et al. 2019, Hu et al. 2025), where the pathogen is a component of a larger community that collectively determines disease severity. Within this pathobiome, multiple pathogens may differ in their abiotic niches, exploit different host tissues, or interact indirectly via the host immune system (Alizon and van Baalen 2008, Abdullah et al. 2017, Bellah et al. 2023). Conversely, they may interact directly by competing for shared resources, nutrients, or infection sites (Smith & Holt, 1996, Strauss et al., 2019). In parallel, a growing body of work shows that the non-pathogenic, host-associated microbiomes can strongly alter plant disease outcomes (Legein et al. 2020, O’Keeffe et al. 2021). Resident commensals may suppress pathogens via resource competition (Smith and Holt 1996), production of inhibitory compounds (Bais et al. 2004), or induction of host defences (Millet et al. 2010). Understanding how pathogens interact both with one another and with the host microbiome is therefore crucial for predicting disease and designing microbiome-informed management strategies (Vishwakarma et al. 2020).

A central mechanism shaping microbial interactions within a community/microbiome is the arrival order of the interacting taxa, known as priority effects (Fukami 2015, Debray et al., 2022). Early-arriving taxa can pre-empt space or resources (Pacheco and Vorholt 2023), alter host physiology (Adame-Álvarez et al. 2014, Anfoka et al. 2016), or manipulate the local environment in ways that favour themselves and disadvantage later arrivals (Ratzke and Gore 2018). Arrival order has been shown to influence pathogen coexistence (Clay et al. 2019, Moya-Ruiz et al. 2024, Chen et al. 2025), disease severity (Lamichhane and Venturi 2015, Marchetto and Power 2018, Clay et al. 2019, Brouwer et al. 2023), and transmission (Péréfarres et al. 2014, Halliday et al. 2020) in co-infecting pathogen systems, making clear the importance of priority effects in predicting disease. Experimental studies on co-infection outcomes and priority effects are, however, inherently missing one key component of pathogen-pathogen interaction, which is the role of the abiotic environment in shaping both pathogen abundance and dispersal across time and the ecological niches occupied by coexisting pathogens. Moving towards a predictive framework (e.g. forecasting models) for multi-pathogen systems thus requires integrating abiotic drivers (e.g. temperature, humidity, precipitation) with pathogen-pathogen interactions, microbiome dynamics, and host phenology and physiology.

Trees provide powerful models for understanding disease ecology in complex, multi-pathogen contexts because of their long-lived nature and thus the large temporal variation in abiotic conditions and repeated exposure to pathogen inoculum across many years (Argiroff et al. 2024). This temporal and ecological continuity makes tree disease systems ideal for tracking how pathogens, commensal microbes, and the environment jointly shape disease trajectories at both within-season and multi-year timescales. Here, we focus on a dual-disease system involving two economically important bacterial pathogens of rosaceous trees: *Erwinia amylovora* (commensal *Ea*), the causal agent of fire blight, and *Pseudomonas syringae* pv*. syringae* (*Pss*), the causal agent of blossom blight. Both pathogens infect flowers and shoots of pear, and both have been intensively studied in agricultural contexts (Whitesides and Spotts 1991, Johnson and Stockwell 1998, Moragrega et al. 2003, Norelli et al. 2003, Hinrichs-Berger 2004, van der Zwet et al. 2012). *Pss* is especially notable for its flexible lifestyle as an epiphytic commensal that can transition to an endophytic pathogen under favorable conditions (Hirano and Upper 2000, Xin et al. 2018). In contrast, *Ea* is a highly destructive vascular pathogen whose outbreaks are strongly shaped by flowering phenology and weather conditions during bloom (Santander et al., 2022, Pedroncelli & Puopolo, 2023).

We focus on the natural infection dynamics of the two pathogens co-circulating in populations of urban Callery pear (*Pyrus calleryana*) trees, an ornamental and invasive tree species in North America (Culley and Hardiman 2007) with known tolerance to fire blight (Van Der Zwet et al. 1974, Waterworth and Clayton 1982). We combine multi-year field sampling, quantitative PCR (qPCR) tracking of pathogens through time, weather-based modelling, and detached-flower experiments to ask (1) how abiotic factors and seasonality shape the abundance and co-occurrence of *Ea* and *Pss;* (2) whether *Ea* and *Pss* directly influence one another’s population size or disease outcome, and whether these interactions are mediated by arrival order, inoculum load, and temperature; and finally (3) how resident bacteria affect disease caused by *Ea* and *Pss*. Despite the agricultural importance of both *Pss* and *Ea*, to the best of our knowledge their co-infection ecology has not yet been well characterized and this Callery pear system is the first documentation of *Ea* and *Pss* co-infecting the same host in nature. By integrating field observations with mechanistic experiments, we show that this dual-disease system is structured less by direct competition between pathogens and more by a hierarchy of abiotic niche partitioning, temporal succession, and context-dependent interactions with the microbiome.

## Methods

### Longitudinal field sampling, processing, and DNA extraction

Between February and October of 2018, 2019, 2023, and 2024, samples were collected monthly from 25 Callery pear (*Pyrus calleryana*) trees in the city of Berkeley, California, USA [37.8756, -122.2733]. For each tree, we selected one healthy and one symptomatic/diseased cluster of flowers and/or leaves, depending on the season. Diseased samples were identified visually by the presence of blackened flowers or shriveled brown leaves. Clusters were cut at the base of the petiole using tree trimmers sterilized with 70% ethanol in between each use, and placed into 14mL centrifugal tubes (ThermoFisher). Samples were weighed and had 10 mL of 0.1M phosphate buffer (0.03M NaH PO□, 0.07M Na HPO ·7H O, 1:10 vol% glycerol, Milli-Q water) added before storage at -20°C until processing.

Samples were flash-thawed at 56°C and homogenized using a FastPrep-24™ 5G Homogenizer (MP Biomedicals) with two ceramic beads at 4.0 m/s for 40 seconds. The resulting supernatant was divided: (i) 1 mL was stored at -80°C for DNA extraction; (ii) 800 µL was combined with 200 µL sterile glycerol and stored at -80°C for culture preservation; and (iii) 100µL was dilution plated for individual bacteria colony isolation. Environmental DNA (eDNA) was extracted using DNeasy PowerSoil Pro Kits (QIAGEN) following the manufacturer’s protocol. For detailed analysis, samples from eight focal trees were selected (n = 257), with most analysis focusing on the February to June period (n = 183), corresponding to flowering and early infection phases of *Ea* and *Pss*.

### Pathogen quantification by qPCR

To track the relative abundances of the two pathogens across space and time, we utilized qPCR. We first validated the specificity of all bacterial primers listed in Table 1 using colony PCR, which had previously been shown to be specific to their respective target bacteria (Gottsberger 2010, Smith et al. 2018, Yoshioka et al. 2020). Strains tested included *E. amylovora* EaT8, *Pss* 16QsV, *P. syringae pv. tomato* DC3000, *P. asturiensis, P. rhizosphaerae, P. moraviensis, P. rhodesiae, and Pantoea sp*. Pa9a-III. PCR reactions were carried out using a Bio-Rad T100 96-Well Digital Touch Screen Thermal Cycler with the following conditions: denaturation at 95°C for 10 min, followed by 25 cycles of 95°C for 30 sec, 60°C for 30 sec, and 72°C for 30 sec, with a final extension at 72°C for 5 min and a hold at 12°C. Amplicons were visualized via gel electrophoresis on 2% agarose gels using a 100 bp DNA ladder (Appendix S1: Fig. S1). PsshrpZ3f / PsshrpZ3r primers were confirmed to be highly specific to *Pss*, QRT-ps16sV1-F / QRT-ps16sV2-R primers were specific to *P. syringae,* and hpEaF / hpEaR primers were specific to an *Erwinia amylovora* isolate collected from our sampling trees.

**Table 1.**
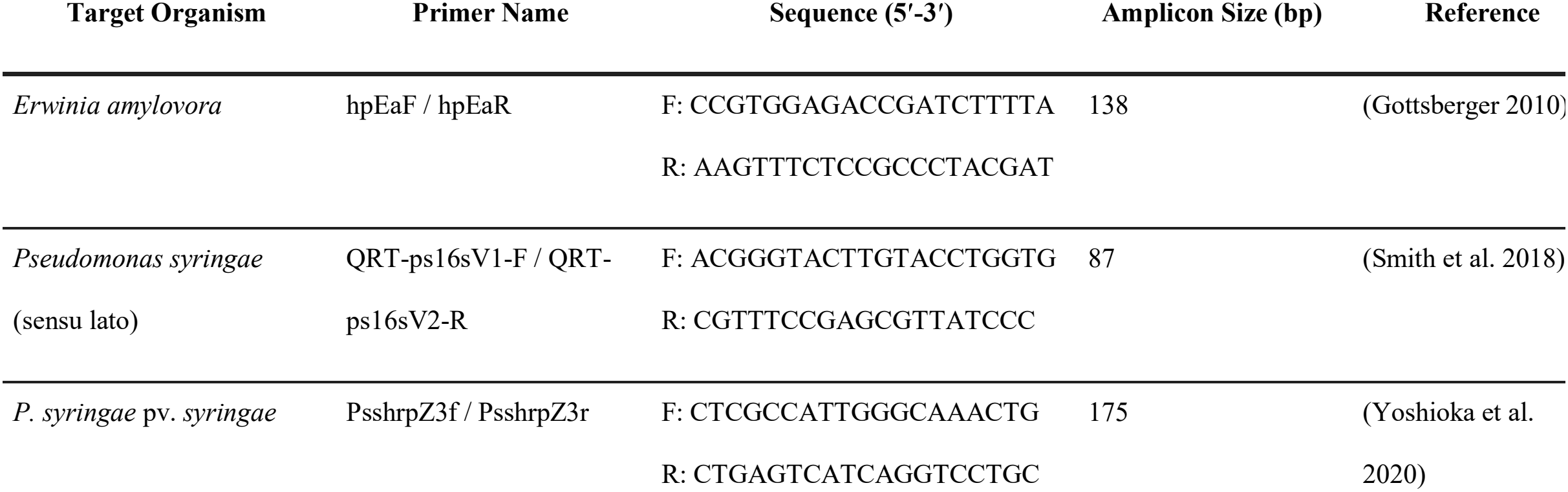
Bacterial primers used for qPCR.

We conducted qPCR using an Applied Biosystems StepOne™ Real-Time PCR System with Thermo Scientific Maxima SYBR Green qPCR Master Mix. Each 25 μL reaction contained 12.5 μL SYBR Master Mix, 0.3 μM forward and reverse primers, 10 nM ROX reference dye, 2.5 μL eDNA template, and 8.95 μL UltraPure Nuclease-Free Water. Thermal cycling consisted of an initial denaturation at 95°C for 10 min, followed by 40 cycles of 95°C for 15 sec and 60°C for 60 sec. We generated standard curves for each target using 1:10 serial dilutions of Pss16QsV and EaT8 cultures, which were then plated out on KB agar and used to calculate CFU/mL. Cycle threshold (Ct) values from environmental samples were compared to these standard curves. We considered samples with estimated concentrations below 10³ CFU/mL as negative for detection.

### Statistical analyses of longitudinal pathogen abundance

All statistical analyses were performed in R version 4.4.3. Data visualization was carried out in ggplot2 package, and statistical significance was defined as p < 0.05 for all tests. Bacteria environmental qPCR concentration data was log_10_ transformed before analyses. Bacterial concentration data comparing healthy and diseased flowers were non-normally distributed based on the Shapiro-Wilk test and exhibited unequal variances according to Levene’s test. As a result, we used the Brunner-Munzel test from the lawstat package (Hui et al. 2008) to compare pathogen abundances between healthy and diseased samples.

To assess co-occurrence patterns, we used Chi-squared tests to evaluate the relationships between the presence and absence of *Pss* and *Ea*. In samples where both pathogens were detected, we applied logistic regression models to examine whether *Ea* concentration predicted the abundance of *Pss*. These analyses were also conducted separately for healthy vs. diseased samples to evaluate potential differences in pathogen interactions under different disease conditions.

To determine the effect of abiotic factors on *Pss* and *Ea*, we obtained data from the Global Historical Climatology Network daily (GHCNd) database via NOAA’s Climate Data Online (CDO) interface. Weather data for each sample were aggregated by averaging values from the day of sampling and the four preceding days. Daily maximum and minimum temperature and cumulative precipitation were obtained from station USC00040693 in Berkeley, CA (37.8744°, -122.2605°). Wind speed and relative humidity were obtained from the nearest available station at Oakland International Airport (37.7178°, -122.23301°), located 17.56 km from the study site, due to a lack of local measurements in Berkeley.

edTo model the relationship between weather factors and bacterial abundance, we created generalized linear mixed models (GLMMs) using the glmmTMB package (McGillycuddy et al. 2025). A Tweedie distribution was chosen to account for Poisson-like zero-inflated data while still accommodating continuous concentration values. We first constructed full models that included all abiotic predictors, with tree identity included as a random effect to account for repeated measures within individual trees. From each model, we extracted estimated effect sizes, standard errors, and confidence intervals for each predictor to assess their direction and strength of influence on bacterial abundance. To identify the most parsimonious model, we then constructed a series of reduced models containing subsets of the abiotic predictors (e.g., individual predictors, pairs, or polynomial terms). We compared models using Akaike Information Criterion (AIC), with models ranked by lowest AIC value. This approach enabled us to determine which specific environmental factors best explained variation in microbial concentrations while avoiding overfitting.

To examine seasonal patterns in pathogen abundance, we performed additional GLMMs testing for an interaction between disease status and sampling month. For this analysis, we restricted the dataset to samples that tested positive for each respective pathogen (*Pss* or *Ea*) to focus on abundance patterns rather than presence/absence. Sampling month was treated as a numeric variable (February = 1 to June = 5), and we used a Gaussian distribution to model log-transformed concentrations. Each model included disease status, numeric month, and their interaction as fixed effects, with tree identity as a random intercept. These models allowed us to assess whether *Pss* and *Ea* exhibited distinct temporal trends in healthy versus diseased tissues.

### 16S rRNA amplicon sequencing and processing

16S rRNA gene amplicon sequencing was performed by Microbiome Insights Inc. using paired end sequencing (2 × 300 bp) targeting the V3-V4 region with primers 341F and 785R. Libraries were prepared following the provider’s standard protocol, including amplicon normalization, PCR amplification, barcoding, and quality control.

16S rRNA gene sequences were processed in R (v4.x) using the DADA2 (Callahan et al. 2016) and phyloseq (McMurdie and Holmes 2013) packages. Paired end reads were trimmed to remove primers, with truncation lengths set to 270 bp for both forward and reverse reads (truncLen = c(270, 270)); default DADA2 quality filtering parameters were used, including maxN = 0, truncQ = 2, and maxEE = 2. Sequence tables from the two sequencing runs were processed separately, chimera filtered using the default consensus method, and then merged.

Contaminants were identified using the decontam package under prevalence based mode with default parameters (method = “prevalence”, default threshold and normalization options), using negative controls to define the contaminant status of each ASV. Chloroplast and mitochondrial sequences were removed, and only pear associated samples were retained. Phyloseq objects were generated at both ASV and genus levels for downstream analysis.

### Identification of pathogen-associated ASVs

ASVs putatively representing the focal pathogens *Erwinia amylovora* and *Pseudomonas syringae* were identified by visually inspecting abundance patterns and pairwise scatterplots of high abundance ASVs. For each candidate ASV pair, abundance values were plotted against one another with a simple linear regression line (geom_smooth(method = “lm”)), and candidates were retained when the relationship approximated a 1:1 line. ASV1 and ASV2 were selected as *Ea* associated candidates, and ASV7 and ASV9 as *Pseudomonas* associated candidates. Representative sequences for these ASVs were extracted, written to FASTA files, and compared against the NCBI nt database using default BLAST parameters (no user specified identity or e-value cutoffs). ASV1 and ASV2 were identified as *Erwinia amylovora* (100% nucleotide identity over the aligned region), ASV3 and ASV10 as *Erwinia billingiae* (100%), ASV17 as a near match to *Ea* (99.77%), and ASV23 as matching *Ea* and/or *E. billingiae* (100%). For *Pseudomonas*, ASV7 shared 100% identity with *Pseudomonas syringae* and closely related lineages (*P. amygdali* and *P. ficuserectae*), and was interpreted as *P. syringae* group; ASV8 matched *P. graminis* (100%), ASV9 was a near match to the *P. syringae* group (99.77%), ASV16 matched *P. coleopterorum* or *P. rhizosphaerae* (100%), and ASV18 matched *P. caspiana* (100%).

### 16S rRNA statistical analyses

To compare seasonal pathogen-associated ASV relative abundance between healthy and diseased tissues, we analyzed putative *Pss* (ASV7) and *Ea* (ASV1) ASVs. Because relative abundance data are proportional and bounded between 0 and 1, values were arcsine-square-root transformed prior to analysis. This transformation has historically been used in microbiome relative-abundance workflows (Kleine Bardenhorst et al. 2021). For each focal ASV, transformed relative abundance was modeled using GLMMs with disease status, month, and their interaction as fixed effects, and tree identity as a random intercept. Month was treated as a continuous variable to test for directional seasonal trends, consistent with the qPCR temporal analyses. Estimated marginal means were calculated using emmeans (Lenth and Piaskowski 2026). and diseased versus healthy contrasts were estimated at each month with month as a categorical variable.

Differential abundance between healthy and diseased samples was evaluated using DESeq2 fitted with a negative-binomial generalized linear model using the design formula: design = ∼ Symptom. Low-information taxa were filtered prior to model fitting using a total-count threshold. Count matrices were coerced to integer form prior to model execution. For each ASV, log2 fold change, Wald statistic, raw p-value, and Benjamini-Hochberg adjusted *p*-value (*q*-value) were computed. Significant ASVs were defined at *q* < 0.05.

To evaluate ecological associations with the known Erwinia ASV (ASV1), pairwise ASV-ASV Spearman correlations were computed across samples using the ASV count matrix. For each ASV *j*, the correlation with ASV1 and the corresponding *p*-value were calculated, followed by Benjamini-Hochberg correction across all tested ASVs. Taxa were considered negatively associated with ASV1 when both of the following criteria were satisfied: (ρ < −0.3 and q < 0.05) For significant ASVs, the mean and standard deviation of abundance were summarized and merged with taxonomic classifications for interpretation.

### Rain response shotgun metagenomics

Six Bradford pear trees in Berkeley, CA were sampled the day before, day of, day after, and five days after rain by collecting 6 leaves. Leaves were stored in 1 mM MgCl2 buffer and frozen at -20C until further processing. Leaves were homogenized using an MP FastPrep 24 5G homogenizer using sterilized ceramic beads. Total DNA from the leaf homogenate was isolated using the Qiagen PowerSoil kit as described by the manufacturer. The DNA concentration was determined using the Qubit dsDNA HS kit. The DNA was sequenced at SeqCoast (New Hampshire, USA) at a sequencing depth of 1 Gbp or 6.7 million reads. Read quality was determined using FastQC (Andrews 2010) and adaptors were removed using Trimmomatic (Bolger et al. 2014) using a sliding window approach. Host DNA was removed to the best of our ability by constructing both a bowtie2 reference library including the hg38 human reference genome, the ‘Golden delicious’ reference genome (NCBI: GCA_002114115.1) and the pear genome (NCBI:txid23211) (Ruhsam 2024) as well as a kraken2 database consisting of the same genomes. Through an iterative approach of three aligning steps and kraken2 classification of reads, unaligned and unclassified reads were used as input for metaphlan using the chocophlan (mpa_vJan25_CHOCOPhlAnSGB_202503) database (Beghini et al. 2021). ANOVA on proportions (ANOPA; Laurencelle and Cousineau 2023) used arcsin-tranformed data with assumption testing via Shapiro-Wilk and Levene’s tests. Two-way ANOVA tested Rain x Genus interactions, and Spearman rank correlations were used to assess the genus-genus relationships within each treatment group to examine temporal changes in microbial interactions. Effect sizes were calculated as eta-squared with interpretation following Cohen’s conventions (small: 0.01-0.06; medium: 0.06-0.14; and large: >0.14 ref). Statistical significance was set at alpha = 0.05. Data manipulation and visualization used tidyverse (Wickham et al. 2019), car (Fox and Weisberg 2019), and ggplot2 (Wickham 2016) packages.

### De Wit replacement series

To investigate competitive interactions between *Pss* and *Ea*, a De Wit replacement series experiment was conducted using young Callery pear flowers. In a replacement series design, two competing species are grown together at varying proportions while maintaining a constant total inoculum density, allowing assessment of competitive interactions, resource utilization, and coexistence (Wit 1960). Under equal competition, population size is expected to change linearly with inoculum proportion, whereas deviations from linearity indicate differences in competitive ability or niche differentiation (Wilson and Lindow 1994).

Young flowers were surface sterilized in 70% ethanol, rinsed with sterile Milli-Q water, air-dried, and inserted stem-first into water agar plates. Bacterial suspensions were adjusted to a final concentration of 10 CFU/mL, and Pss and Ea were mixed at proportions of 1:0, 1:5, 1:1, 5:1, and 0:1. Flowers were subsequently inoculated with 10 μL of the bacterial mixtures and incubated at 30-32°C for five days. Bacterial populations were quantified by extracting flower ooze, performing serial dilutions, plating on KB agar, incubating plates for 48 hours at 30-32°C, and determining CFU/mL.

Expected population sizes for each strain were calculated from monoculture yield and inoculum proportion, following Wilson and Lindow (1994). For each mixed inoculation, relative yield was calculated as the population size of a strain in co-inoculation divided by its population size in monoculture: RY_Pss_ = Y_Pss population in mixture_ / Y_Pss population in monoculture_; RY_Ea_ = Y_Ea population in mixture_ / Y_Ea population in monoculture_; and RYT = RY_Pss_ + RY_Ea_. An RYT of 1 was interpreted as consistent with complete overlap in resource use, whereas RYT values greater than 1 indicated greater combined yield in mixture than expected and were interpreted as evidence for increased coexistence or niche differentiation (Harper 1977).

To test whether final population size followed the expected linear relationship with inoculum proportion, population data were analyzed using the adjusted-log model described by Wilson and Lindow (1994). For each strain, CFU/mL values were log_10_-transformed and adjusted by subtracting the log□ of that strain’s initial inoculum proportion: log (population size_ij_) - log_10_(i) = mean□ + normal error_ij_, where i represents inoculum proportion and j represents the flower replicate. Under the null expectation of linear replacement, adjusted-log means should be equal across inoculum proportions. For *Pss*, the adjustment used the initial proportion of *Pss*; for *Ea*, the adjustment used the initial proportion of *Ea*. Treatments in which the focal strain was absent were excluded from the corresponding strain analysis.

Adjusted-log population size was modeled as a function of inoculum proportion using linear models in R, with inoculum proportion treated as a categorical variable. Equality of adjusted-log means across proportions was evaluated using ANOVA. When the overall test indicated deviation from linearity, post-hoc comparisons were performed using estimated marginal means. Dunnett contrasts were used to compare each co-inoculation treatment with the corresponding monoculture expectation, and Tukey-adjusted pairwise comparisons were used to compare adjusted-log means among inoculum proportions.

### Priority effect detached flower assays

We collected Callery pear flowers at the “popcorn” stage (petals closed, pink stamens clustered), early stage (pink stamens spread, up to two brown), or medium-aged stage (≥50% pink stamens). We surface-sterilized flowers by submerging them in 70% ethanol for 30 seconds, followed by three rinses in sterile Milli-Q water. Each flower was then placed into 2 mL of 1.2% water agar within a well of a sterile 24-well plate.

Bacterial inocula were prepared by streaking bacterial strains onto KB agar plates and incubating them for 48 hours at 28°C. Colonies were scraped and resuspended in sterile 10 mM MgCl_2_, then washed twice with MgCl_2_ and resuspended in the same buffer. Optical density was measured using a Tecan Infinite F50 plate reader, and all suspensions were diluted to an OD□□□ of 0.1.

For synthetic community (“SynCom”) treatments, we chose representative bacterial strains based on 16S microbiome sequencing data. Bacterial strains were mixed in equal-volume ratios prior to application. SynCom strains *Pantoea agglomerans* SC2, *Massilia aurea* SC9, *Pseudomonas asturiensis* SC10, *P. rhizosphaerae* SC14*, P. moraviensis* SC16, *P. rhodesiae* SC25, and *Pantoea allii* SC26 were obtained from Mehlferber et al. (2023). Each flower received a 10 μL droplet of inoculum, which was gently applied to the stigma, all anthers, and then drawn down into the base of the flower.

To explore the importance of priority effects/arrival order on pathogen establishment and competition, we inoculated detached flowers with each pathogen alone or together and at the same time or staggered. We tested two inoculation regimes. In the 4-day delay treatment (established microbiome), flowers were inoculated with *Ea*, *Pss*, or MgCl_2_ on day 0, followed by a second inoculation 4 days later with *Ea* or MgCl_2_. Each treatment combination was tested with 9 replicates at 17°C and 6 replicates at 28°C. In the 1.5-day delay treatment (establishing microbiome), flowers were inoculated on day 0 with *Ea*, *Pss*, syncom *Pantoea*, syncom *Pseudomonas*, full syncom, or MgCl_2_ (Supplementary table 2). then reinoculated 38 hours later with *Ea*, *Pss*, or MgCl_2_. Syncom members include Each treatment combination was replicated 11 times at 17°C and 8 times at 28°C.

We scored disease severity daily using a 1-5 scale: 1 = healthy (green center, pink or aged-appropriate brown anthers, white stamens), 2 = browning of the center and blackening or shriveling at stigma/stamen tips, 3 = some blackening in the flower center and/or >50% blackened stamen tips, 4 = black exudate in the flower center with >50% fully blackened stamens and some sepal browning when viewed from below, 5 = >90% fully blackened stamens with pronounced sepal blackening (Fig. 1).

**Figure 1.**
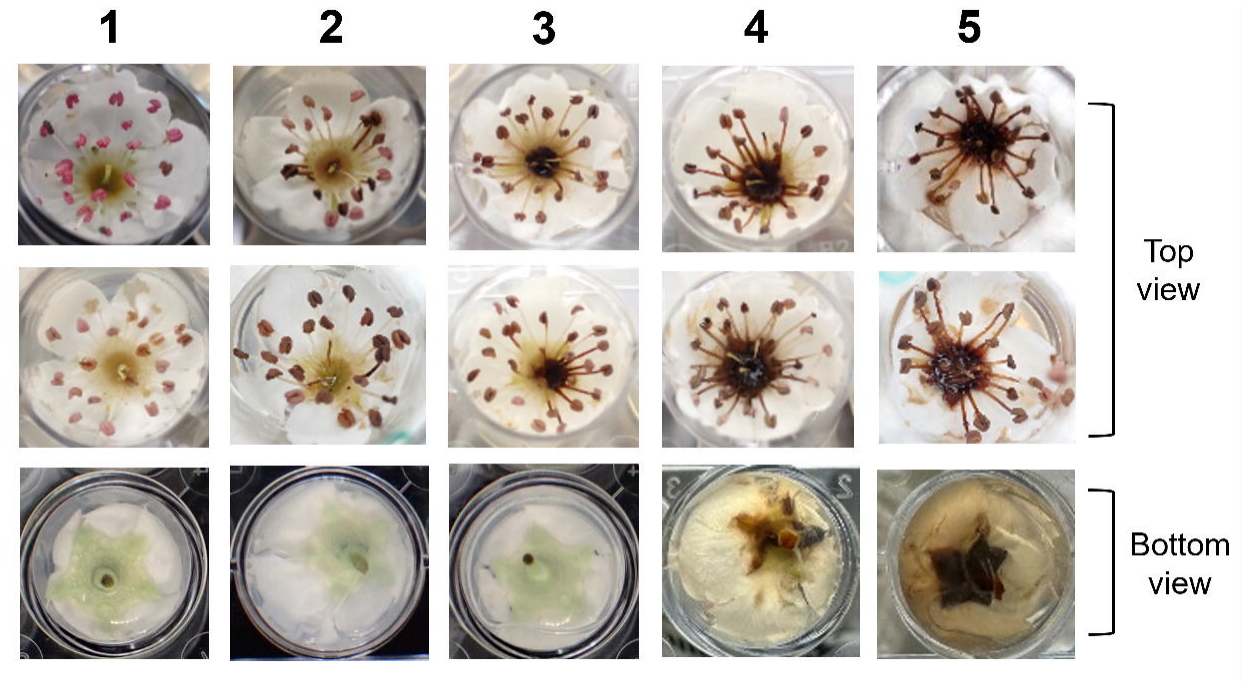
Visual guide to floral disease progression scores, from 1 (healthy) to 5 (most diseased).

To quantify disease progression in flower inoculation assays, we calculated area under the disease progress curve (AUDPC) for each flower using the trapezoidal AUDPC method using the agricolae package. Overall AUDPC distributions were non-normal and heteroskedastic; therefore, differences among treatments were tested using a Kruskal-Wallis test followed by Dunn’s post hoc contrasts with Benjamini-Hochberg false discovery rate correction. When a significant interaction between initial inoculation and secondary treatment was detected, we performed planned post hoc analyses stratified by the identity of the first colonist. Where residuals met assumptions of normality and homoscedasticity, parametric ANOVA followed by Tukey’s HSD was used. Treatments were defined by the Day 0→Day 4 (or Day 1.5) inoculation sequence (e.g. *Ea*→*Ea*, *Pss*→MgCl_2_, *Pantoea*→*Ea*).

## Results

### Description of a naturally occurring dual pathogen system in urban Callery Pear

We sampled 25 trees every month for 4 years (2018, 2019, 2023, 2024). Out of the 25 sampling timepoints, we found symptomatic tissue (Figure 2A, B) in 385/551 trees. The time point with the fewest proportion of diseased samples was February (4/37 trees), followed by March (19/85 trees). Fire blight has been previously described on Callery pear in California (Dreistadt et al. 2016) and using a representative strain of the causal agent, *Ea* (isolate EaT8 collected from a tree within our sampling design in 2022), we were able to recapitulate disease symptoms in pear blossoms (Holtappels et al. 2025). However, we discovered early in sampling that a second pathogen, *Pss*, was also co-circulating and causing similar symptoms (Figure 2A). Previous work from our group experimentally confirmed pathogenicity of a representative *Pss* strain (Pss16QsV) isolated from these trees using immature pear fruit assays (Holtappels et al. 2023).

**Figure 2.**
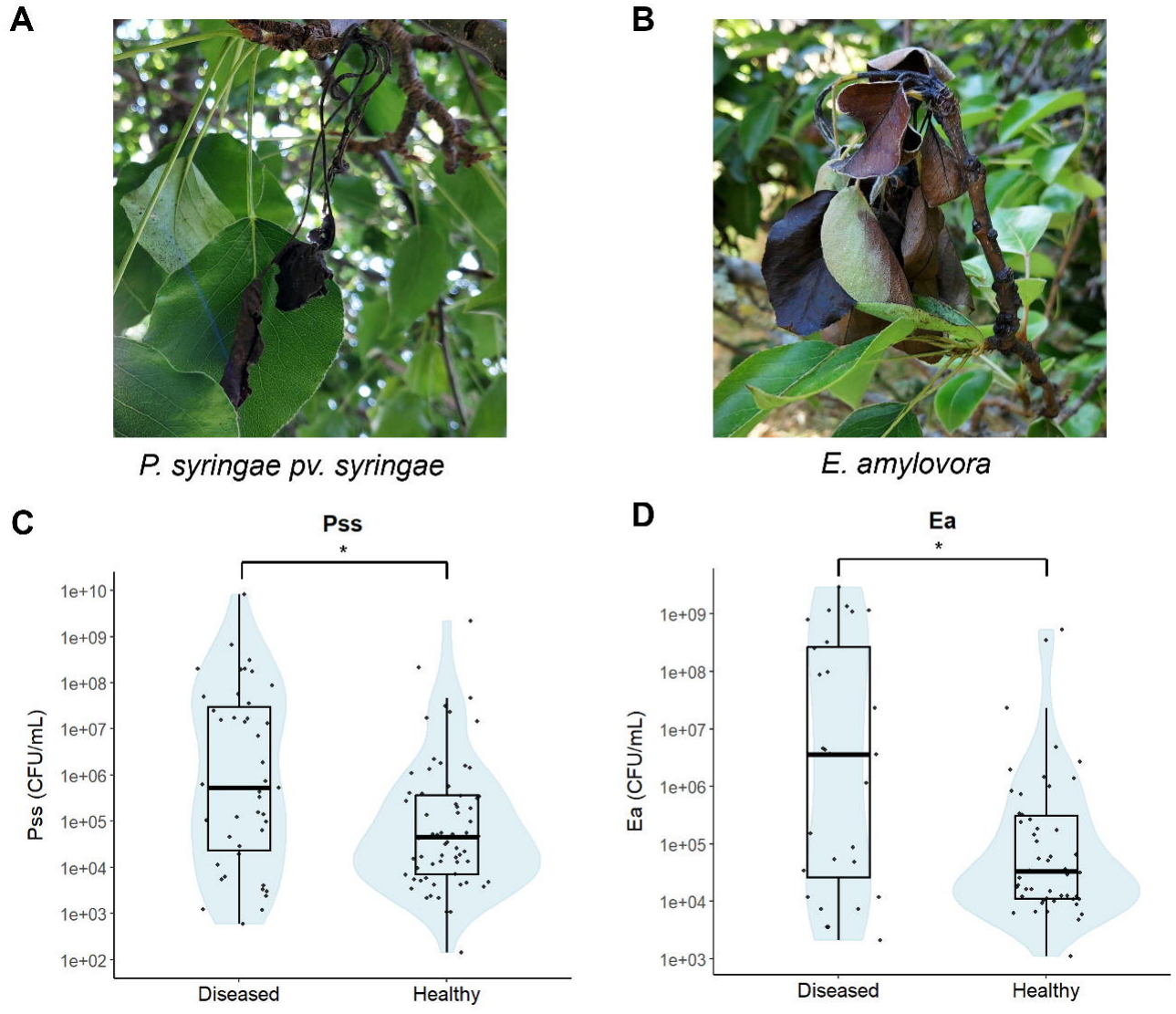
(A, B) Field examples of typical disease symptoms. (A) Blossom blight caused by *Pss*. (B) Fire blight caused by *Ea*. (C, D) Quantification of (C) *Pss* (n = 107) and (D) *Ea* (n = 78) abundance (Log CFU/mL) in diseased and healthy samples via qPCR for samples. Violin plots show the data distribution, boxes represent 25-75% of data, and bars represent 10-90% of data.

To investigate the microbial agents causing disease symptoms in Callery pear, we first analyzed the floral and leaf microbiomes across our samples using 16S rRNA gene amplicon sequencing. We found that ASVs classified as *Erwinia* were significantly enriched in diseased compared to healthy samples (ASV 1: *p* = 5.26 x 10^-8^; ASV 2: *p* = 2.08 x 10^-7^). To confirm and quantify these findings, we measured the abundance of *Pss* and *Ea* in 8 trees using qPCR. For both taxa, concentrations were significantly higher in diseased flower samples (Brunner-Menzel test; Pss: *p* = 0.0105; Ea: *p* = 0.0195) (Fig. 2B-C). We also measured *P. syringae sensu lato (Ps),* which includes all bacteria within the *P. syringae* species complex and encompasses both pathogenic and non-pathogenic strains. *Ps* was detected within 180/183 samples, and concentrations were significantly higher in diseased compared to healthy samples (Brunner-Menzel test, *p* = 2.77 x 10^-6^) (Appendix S1: Fig. S2).

### Despite co-occurrence of Pss and Ea, there is no direct correlation between co-occurrence and pathogen population

Despite frequent co-occurrence of *Pss* and *Ea* in floral samples, their presence/absence relationship was weak overall and varied by host health status. Out of 183 total samples, 41 (22.4%) contained both *Pss* and *Ea*, while 66 samples contained *Pss* alone, 37 contained *Ea* alone, and 39 had neither (Fig. 3A). A chi-squared test revealed no significant deviation from random co-occurrence (χ² = 1.55, *p* = 0.21), indicating no global association between pathogen presence. However, when stratified by host health, co-occurrence patterns diverged. In healthy samples, *Pss* and *Ea* were less likely to be found together than expected by chance (χ² = 4.07, *p* = 0.043). In contrast, co-infection rates in diseased samples were not significantly different from random (χ² = 0.16, p = 0.68), consistent with the possibility that either pathogen can cause disease independently or in combination. Notably, 16 samples that were classified as diseased did not have a detectable amount of either *Pss* or *Ea,* most likely due to reduced densities at the end of an infection cycle (i.e. symptoms remained after pathogen population was no longer high.)

**Figure 3.**
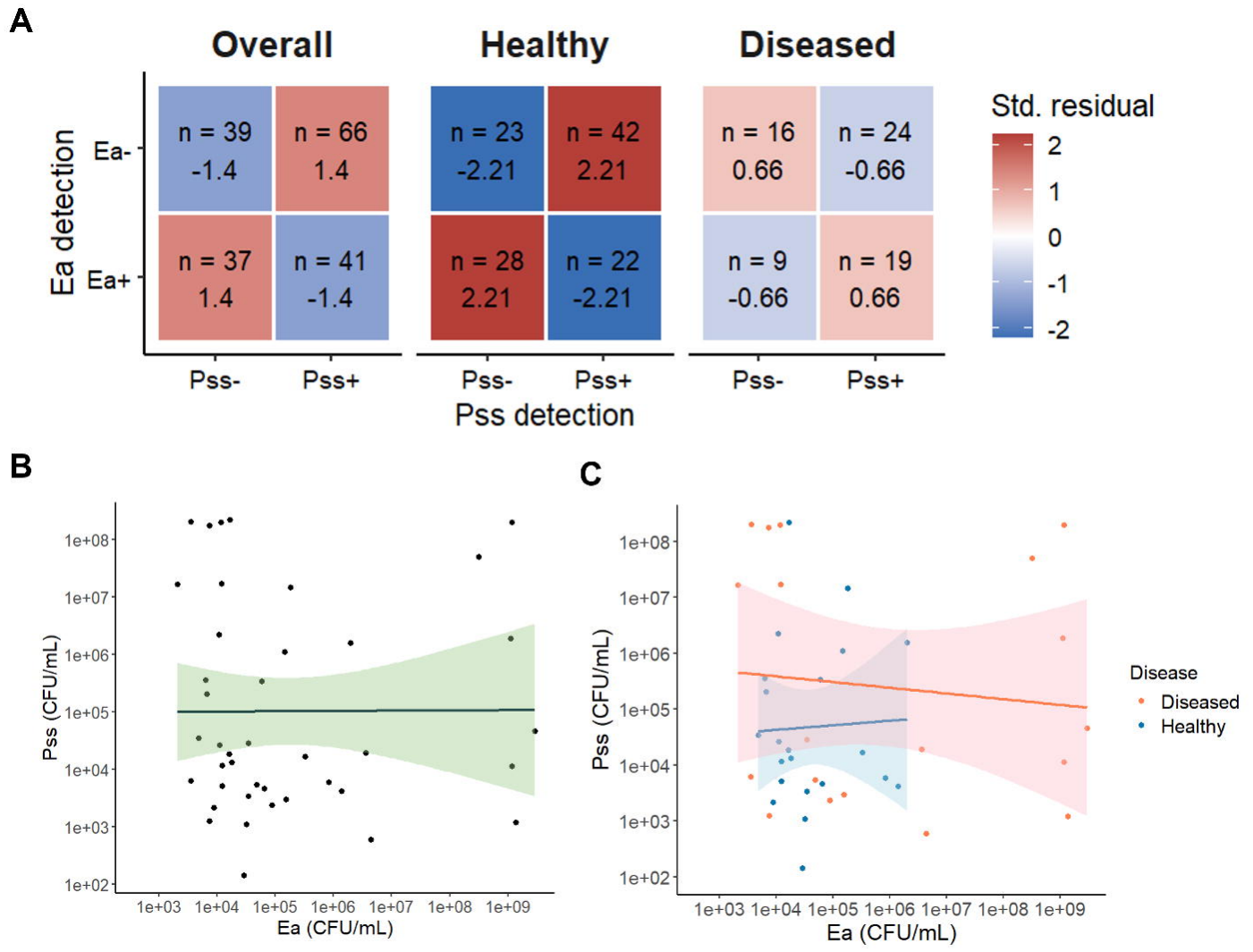
(A) Standardized residual heatmap from chi-square tests of *Ea* and *Pss* co-occurrence based on detectable presence/absence. Separate heatmaps show co-occurrence patterns across all samples, healthy samples, and diseased samples. Numbers within each cell indicate the observed sample count and standardized residual, with red indicating more observations than expected under independence and blue indicating fewer observations than expected. (B) Linear regression of *Pss* vs. *Ea* abundance (Log CFU/mL) for all samples where both pathogens were detected (n = 41). (C) The same regression stratified by host tissue health status, either diseased (orange) or healthy (blue). In both panels, points represent individual samples, solid lines show the linear model fit, and shaded ribbons represent the 95% confidence interval.

To further explore whether co-occurence influenced pathogen abundance, we examined *Pss* and *Ea* concentrations in the 41 co-occurring samples. Linear regression analysis revealed no significant correlation between the concentrations of the two pathogens (Fig. 3B, R^2^ = 2.71 x 10^-5^, *p* = 0.974), suggesting that their abundances are not tightly linked when they co-occur. We also tested whether this relationship varied across host conditions. In both healthy and diseased tissues, no significant effect of *Ea* concentration on *Pss* abundance was observed (Fig. 3C, Diseased: R^2^ = 0.0126, *p* = 0.6473; Healthy: R^2^ = 0.001863, *p* = 0.8487). These results indicate that *Pss* and *Ea* are both independently enriched in diseased tissues but do not appear to directly influence each other’s population size at the flower or leaf level even when co-infecting.

### Temporal dynamics of the Callery Pear multi-disease system

To understand the seasonal dynamics of this system, we examined pathogen abundance over time using qPCR. Overall, *Pss* concentrations were highest in the early months and declined over time, while *Ea* concentrations started low and increased as the season progressed (Fig. 4A). To analyze these trends relative to disease, we used GLMMs to test for the effects of month and disease status on pathogen abundance. For *Pss*, we observed a significant decline in concentration over time in diseased tissues (β = -1.14 ± 0.24, p <0.001; Fig. 4C), while the decline was much weaker in healthy tissues, as indicated by a significant symptom-by-month interaction (β = 0.85 ± 0.28, p = 0.0029). *Pss* abundance was also significantly higher in diseased compared to healthy samples early in the season (β = -4.18 ± 1.01, p < 0.001). These results indicate that *Pss* is more abundant in diseased tissues earlier in the season and declines thereafter.

**Figure 4.**
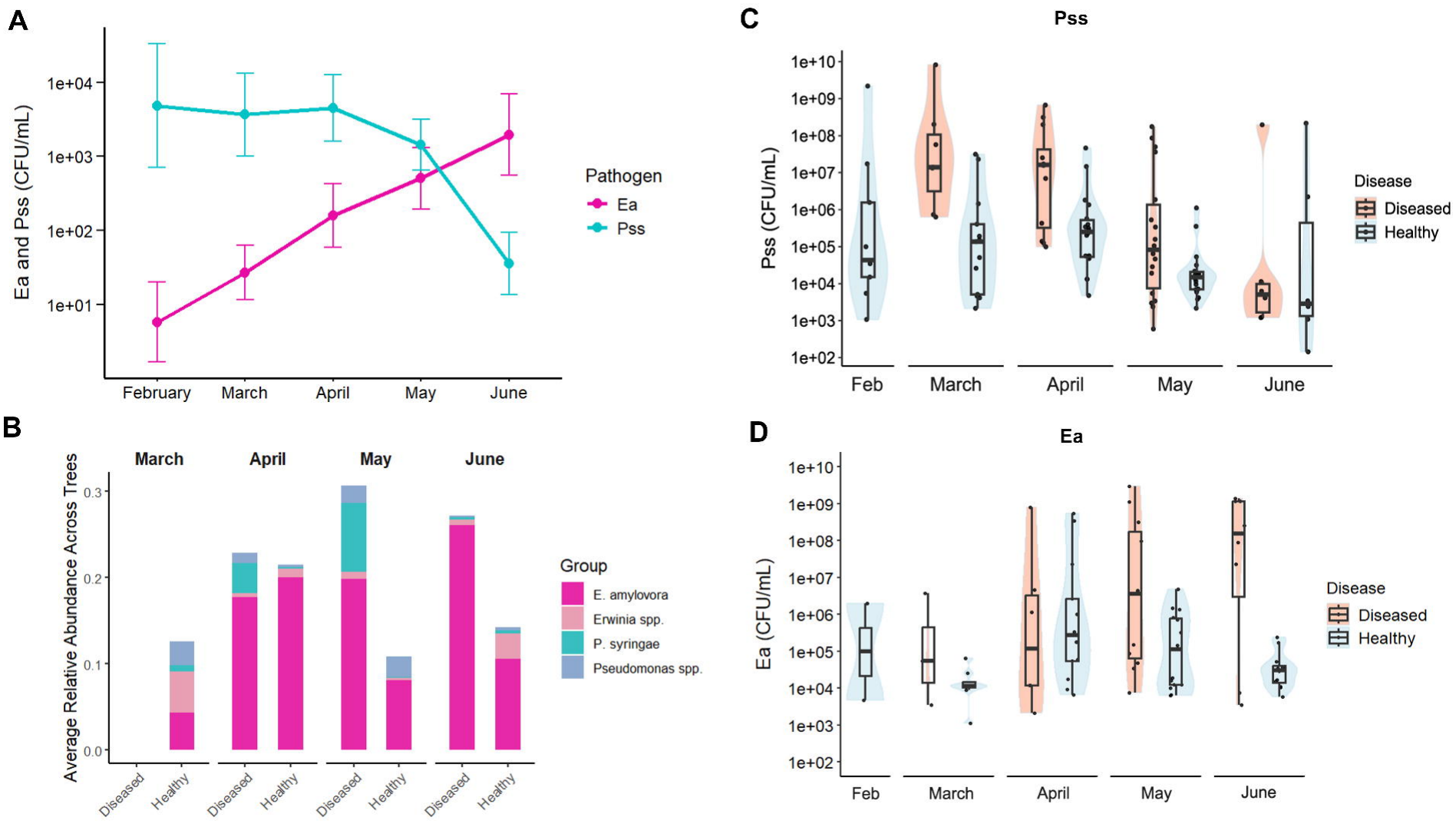
(A) Temporal trends of *Pss* (blue) and *Ea* (pink) mean abundance (Log CFU/mL) from February to June as determined by qPCR. Error bars represent standard error. (B) Relative abundance of putative *Ea, Erwinia spp., Pss, and Pseudomonas spp.* ASVs based on 16S rRNA sequencing grouped by month from March to June. (C, D) Abundance of *Pss* (C) and *Ea* (D) determined by qPCR in diseased (orange) and healthy (blue) samples, grouped by month from February to June.

In contrast, *Ea* concentrations increased significantly over time in diseased tissues (β = 0.83 ± 0.30, p = 0.0053; Fig. 4D), but this seasonal increase was absent in healthy tissues, resulting in a significant symptom-by-month interaction (β = -0.87 ± 0.35, p = 0.0125). These results indicate that *Ea* became increasingly associated with diseased tissues later in the season.

16S rRNA profiling of whole microbial communities from 2018 and 2019 provided an ASV-level view of *Pss*-, *Ea*-, *Pseudomonas*-, and *Erwinia*-associated relative abundance across the early season (Fig. 4B). To analyze temporal trends, we used GLMMs to test for the effects of month and disease status on arcsine transformed relative abundances. The relative abundance of the putative *Pss*-associated ASV (ASV7) did not show a directional change across early months in either diseased (β = -0.03 ± 0.03, p = 0.26) and the symptom-by-month interaction was not significant (β = 0.04 ± 0.04, p = 0.39). Instead, *Pss* relative abundance was highest in diseased tissues in May. Month-specific contrasts showed significantly higher *Pss* relative abundance in diseased than healthy samples in May (estimate = 0.14 ± 0.055, p = 0.0125), but not in April (estimate = 0.06 ± 0.06, p = 0.24) or June (estimate = -0.0058 ± 0.06, p = 0.92).

For *Ea* (ASV1), relative abundances in diseased samples showed no significant temporal trend (β = 0.06 ± 0.04, p = 0.13), but the symptom-by-month interaction was significant (β = - 0.13 ± 0.057, p = 0.022), indicating different temporal patterns in healthy and diseased tissues. *Ea* relative abundance did not differ significantly between diseased and healthy samples in April (estimate = -0.038 ± 0.081, p = 0.641), but was significantly higher in diseased samples in May (estimate = 0.174 ± 0.081, p = 0.0306) and June (estimate = 0.224 ± 0.081, p = 0.0054). Together, these results suggest that *Pss* and *Ea* occupy distinct temporal niches in their disease associations, with *Pss* dominating early-season infections while *Ea* becoming more prevalent later in the season.

### Abiotic factors and seasonality explain Pss and Ea dynamics

To identify abiotic drivers of *Pss* and *Ea* abundance, we fitted GLMMs with a Tweedie distribution, using tree as a random effect. We compared models with combinations of maximum daily temperature (Tmax), total daily precipitation, average relative humidity, and wind speed, averaging values from the day of sampling and the four preceding days. For *Pss*, the most parsimonious model included only Tmax which was a significant improvement over the null model (AIC = 856.63 vs. 867.61; ANOVA, p = 0.0003144). Adding a quadratic polynomial term for Tmax did not improve the model fit (AIC = 857.21). As shown in the full model, Tmax had a significant negative linear effect on *Pss* abundance (Fig. 5A).

**Figure 5.**
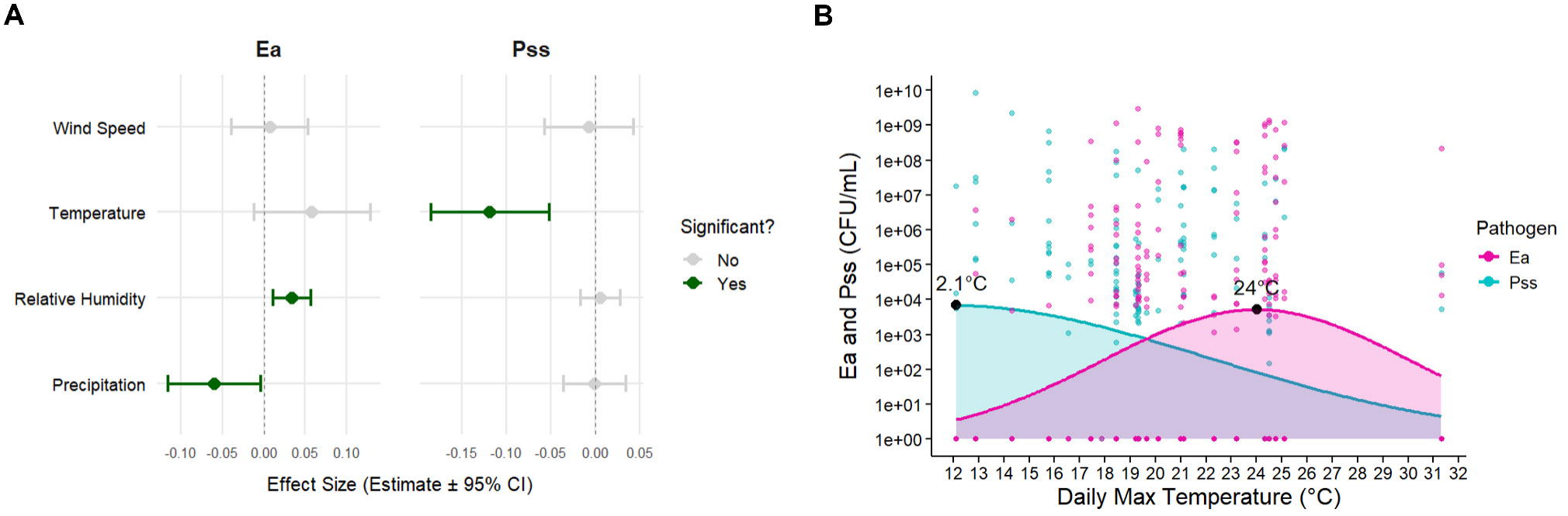
(A) Effect size plot showing estimates and 95% confidence intervals (CIs) for abiotic variables from GLMMs predicting *Ea* (left) and *Pss* (right) abundance. Significant predictors (whose 95% CIs do not cross zero) are shown in green. (B) Predicted thermal performance curves for *Ea* (pink) and *Pss* (blue) abundance (CFU/mL) based on GLMMs incorporating a quadratic polynomial term for daily maximum temperature. Points show the raw observational data for *Ea* (pink) and *Pss* (blue). Predicted optima from the models are 12.1°C for *Pss* and 24.0°C for *Ea*.

For *Ea* abundance, a model including polynomial terms for Tmax and a linear term for precipitation significantly improved upon the null model (AIC decreased from 846.50 to 827.71; ANOVA, p = 1.71 x 10^-5^). The addition of relative humidity resulted in an equally parsimonious model with the lowest AIC (AIC = 827.11; ANOVA, p = 0.1064) and was retained as the final model. In this model for *Ea*, relative humidity had a significant positive effect, while precipitation had a significant negative effect on abundance (Fig. 5A).

To visualize the thermal niches, we plotted the predicted pathogen abundance from the polynomial models against Tmax (Fig. 5B). The two pathogens exhibited distinct thermal optima. *Pss* abundance peaked at a lower temperature (12.1°C), whereas *Ea* abundance peaked at a higher temperature (24.0°C), indicating a clear difference in their thermal niche.

Because precipitation showed an unexpected negative association with *Ea* abundance, we tested whether precipitation was confounded with seasonal weather patterns. Across unique sampling dates, precipitation was strongly negatively correlated with sampling month (Spearman’s ρ = -0.73, p = 8.0 × 10^-5^) and negatively correlated with Tmax (ρ = -0.53, p = 0.0098). In contrast, Tmax strongly positively correlated with sampling month (ρ = 0.82, p = 1.53 × 10^-6^). These correlations indicate that rainfall occurred primarily during cooler early-season sampling periods, whereas warmer conditions occurred later in the season when *Ea* abundance was higher. Therefore, the negative precipitation coefficient in the seasonal GLMM likely reflects covariance between precipitation, temperature, and sampling date rather than evidence that rain directly suppresses Ea abundance. Because precipitation was seasonally structured, we separately examined genus-level microbial dynamics around individual rain events using shotgun metagenomics. These analyses are presented in Appendix S1: Fig. S4 and suggest rain-associated increases in *Erwinia* and *Pseudomonas* relative abundance.

### Experimental tests of competition between Pss and Ea depend on inoculum proportion, temperature, and arrival order

Given the distinct temporal and thermal niches of *Pss* and *Ea* observed in the field, we next tested whether interactions between these pathogens depend on both relative starting abundance and order of arrival. We first used a De Wit replacement series design where *Pss* and *Ea* were inoculated in sterile detached pear blossoms at different ratios to determine whether final population sizes followed the expected linear relationship under equal competition (Fig. 6A, B). Expected population sizes were calculated from monoculture population size and inoculum proportion, following Wilson and Lindow (1994).

**Figure 6.**
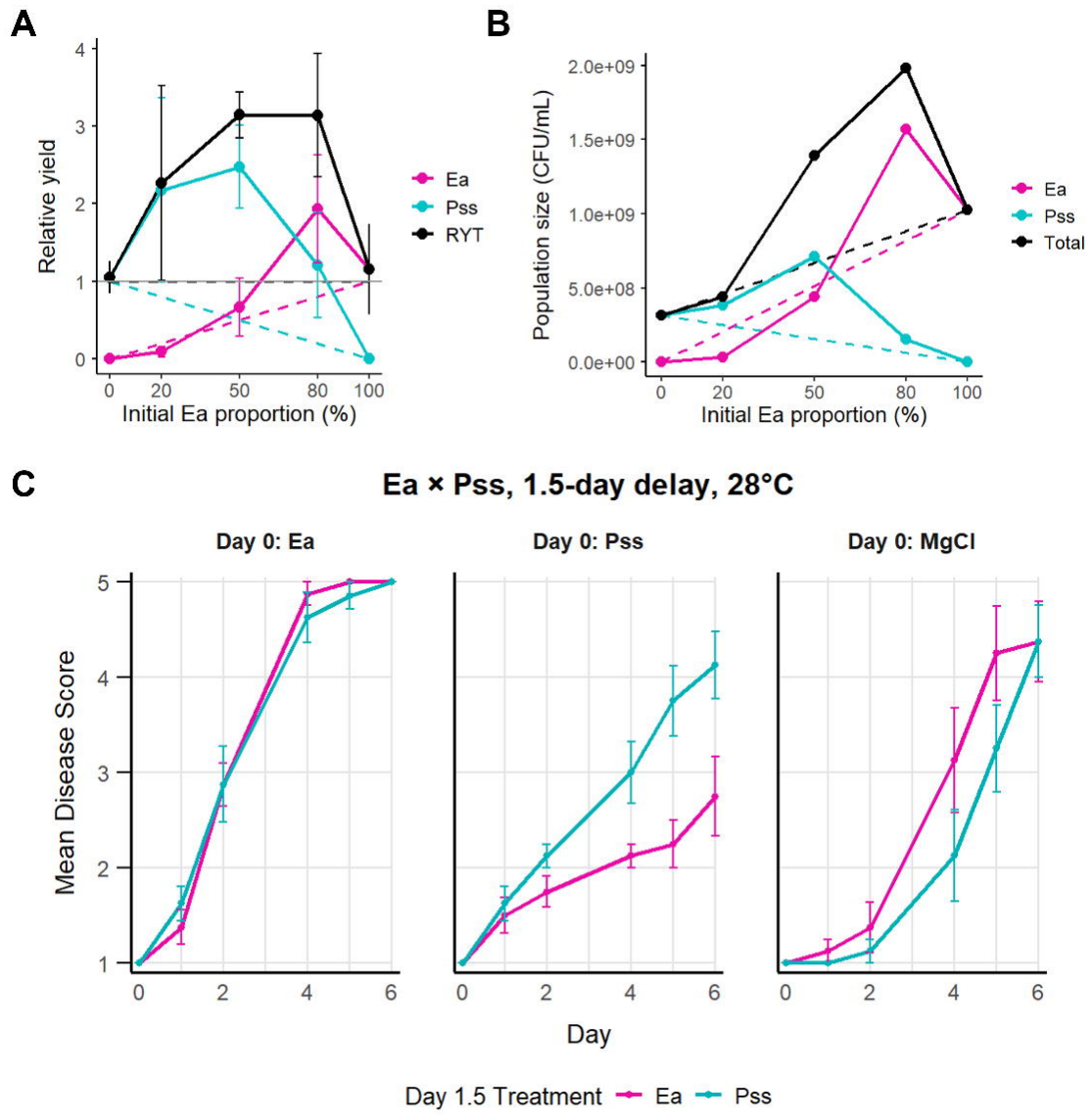
(A) Relative yield of *Pss* (blue), *Ea* (pink), and relative yield total (RYT) (black) across a De Wit replacement series in which the initial proportion of *Pss:Ea* was varied while total inoculum density was held constant. Solid lines show observed mean relative yield, and dashed lines show the expected replacement-series relationship under proportional yield. Error bars show standard error. (B) Population size of *Pss*, *Ea*, and total bacteria across the same replacement series, shown as CFU/mL. Solid lines show observed mean population size, and dashed lines show expected population size based on monoculture yield and inoculum proportion. (C) Mean disease score (1–5 scale) over six days in detached blossoms at 28°C and inoculated with a 1.5-day delay of *Ea* (pink) or *Pss* (blue). Plots are separated by the Day 0 treatment. Lines show mean disease progression, and error bars show standard error. Full graphs including day 1.5 MgCl_2_ control are shown in Figure S5B.

Relative yield total (RYT) exceeded 1 across the co-inoculation treatments (mean = 2.85), indicating that mixed inoculations produced greater combined bacterial yield than expected and suggesting high levels of coexistence (Fig. 6A). Population-size plots showed that *Pss* and *Ea* did not respond symmetrically across the replacement series (Fig. 6B). *Pss* populations were elevated above their expected values at some intermediate proportions, whereas *Ea* populations increased most strongly when *Ea* represented a larger fraction of the initial inoculum. Total population size was highest in mixed inoculations, consistent with elevated RYT.

However, adjusted-log linearity tests showed that *Pss* did not significantly deviate from linearity (F = 1.30, p = 0.315), with positive but nonsignificant deviations in co-inoculation treatments relative to *Pss* alone. *Ea* showed a significant overall deviation from linearity (F = 3.65, p = 0.0478), but post-hoc Dunnett comparisons showed that no *Ea* co-inoculation treatment differed significantly from the *Ea* monoculture expectation. Tukey pairwise comparisons indicated that adjusted *Ea* population size was significantly higher at 80% *Ea* than at 20% *Ea* (estimate= -1.1019, p = 0.0335), suggesting that *Ea* tends to perform poorly when initially rare but better when initially common.

Together, these results suggest that *Pss* and *Ea* do not exert strong effects on each other’s population sizes under simultaneous inoculation. Although total yield was elevated in mixed treatments, neither strain showed significant deviation from its monoculture-based expectation. Thus, the replacement-series assay does not support strong competition or facilitation between *Pss* and *Ea*, consistent with field observations that *Pss* and *Ea* abundances were not tightly linked during co-occurrence.

We then tested whether pathogen arrival order altered disease outcomes under controlled conditions. Using a detached pear blossom assay, we manipulated both temperature (17°C vs. 28°C) and the delay between sequential pathogen inoculations (1.5 days vs. 4 days). Sterilized flowers were first inoculated with either *Pss*, *Ea*, or MgCl buffer control, followed by challenge inoculation with the alternate pathogen after the specified delay. Disease progression was monitored daily for six days following the initial inoculation and summarized as the area under the disease progress curve (AUDPC).

Across both temperatures, disease progression was strongly dependent on the length of the inoculation delay between the pathogens/buffer. When the second pathogen was introduced after a 4-day delay, disease outcomes were determined almost entirely by the identity of the first (day 0) inoculation (Appendix S1: Fig. S5A). In both the 17°C and 28°C treatments, ANOVAs revealed a significant effect of the day 0 treatment on disease severity (17°C: F = 25.092, p = 3.47 x 10^-8^; 28°C: F = 53.546, p = 4.01 x 10^-10^), with no detectable influence of the second inoculation (17°C: F = 0.705, p = 0.405; 28°C: F = 1.069, p = 0.310) or its interaction with the first (17°C: F = 0.332, p = 0.719; 28°C: F = 2.066, p = 0.146). These results indicate that once disease was established by the initial pathogen, late-arriving challengers had little capacity to modify disease progression.

In contrast, priority effects were more nuanced when the delay between inoculations was reduced to 1.5 days and varied with temperature. At 17°C (Appendix S1: Fig. S5C), disease severity was again driven solely by the identity of the first inoculating pathogen (F = 22.60, p < 2 x 10^-16^), with no significant effects of the second inoculation (F = 1.55, p = 0.215) or the interaction between first and second treatments (F = 0.72, p = 0.702).

At 28°C, however, disease outcomes depended on both pathogen identity and arrival order (Fig. 6C). Under these warmer conditions, we detected significant effects of the day 0 treatment (F = 46.05, p < 2 x 10^-16^), the day 1.5 treatment (F = 4.92, p = 0.0088), and their interaction (F = 2.70, p = 0.0050), indicating that the effect of the second inoculation depended on which pathogen arrived first. To resolve the source of this interaction, we analyzed subsets of the data based on the identity of the initial pathogen. When *Ea* was the first colonist, the second inoculation had no significant effect on disease severity (F = 0.77, p = 0.477). In contrast, when *Pss* was the initial colonist, the identity of the second pathogen significantly altered disease outcomes (F = 5.78, p = 0.01). Post-hoc Tukey HSD tests revealed that inoculation with *Ea* 1.5 days after *Pss* significantly reduced disease severity relative to repeated *Pss* inoculation (difference = 0.292, p = 0.008).

Together, these results demonstrate that interactions between *Pss* and *Ea* are context-dependent on starting population, temperature, and arrival timing. While *Pss* and *Ea* appear to act independently at longer timescales, early interactions under warmer conditions allow *Ea* to partially suppress *Pss*-driven disease when it arrives shortly after *Pss*. This experimentally confirms that differences in thermal performance and seasonal timing can translate into asymmetric priority effects, linking field-observed temporal niche partitioning and disease outcomes in this multi-pathogen system.

### Early-arriving commensals alter pathogen outcomes

To identify bacteria taxa associated with healthy versus diseased blossoms, we first compared ASV abundance between healthy and diseased samples using DESeq2 (Fig. 7A). Among the top 20 significantly differentially abundant ASVs ranked by absolute difference, 4 were enriched in disease, including ASVs belonging to *Erwinia* (ASV 1: *p* = 5.26 x 10^-8^; ASV 2: *p* = 2.08 x 10^-7^), *Pseudomonas* (p = 0.000961), and an unassigned genus within *Enterobacterales* (p = 1.57 x 10^-16^). 16 ASVs were depleted in diseased samples, including ASVs assigned to *Erwinia, Pseudomonas, Massilia, Sphingomonas, Kineococcus, and 1174-901-12* lineages (Supplemental Table 1). In total, 553/3472 ASVs were found to be significantly differentially abundant between healthy and diseased samples (Table S1). These patterns indicate there is substantial restructuring of floral bacterial communities in response to disease.

**Figure 7.**
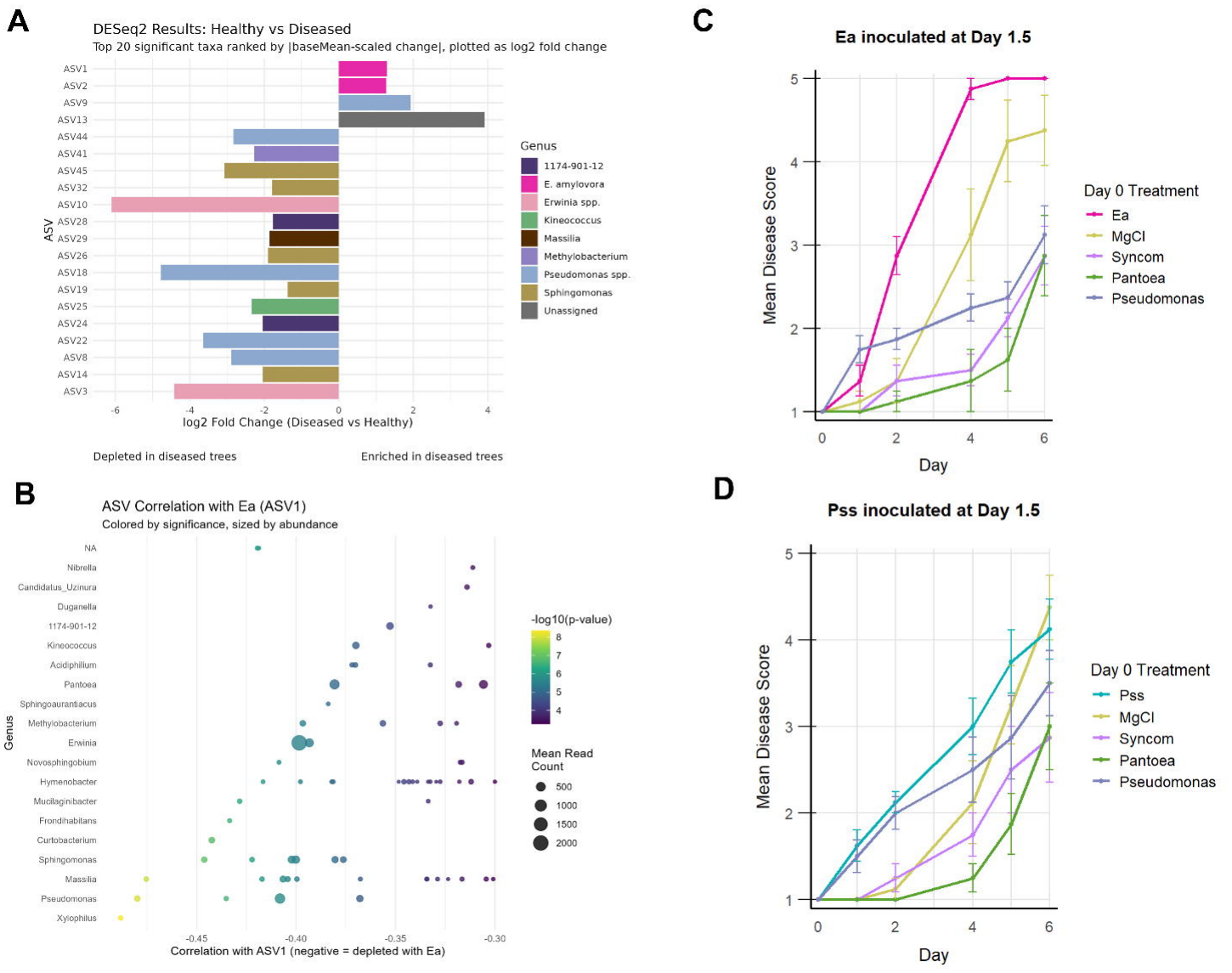
(A) DESeq2 of top 20 significant ASVs in healthy vs. diseased samples. Bars represent log_2_-fold change in abundance, with negative values indicating depletion in diseased samples and positive values indicating enrichment in diseased samples. (B) Correlated bacterial genera in *Ea*-positive samples, ordered by the strength of their negative correlation with the putative disease-causing *Ea* ASV (ASV1). Point color indicates −log_10_(p-value), and point size reflects mean read count. (C-D) Mean disease score (1-5 scale) over six days in detached flowers held at 28°C. Flowers were pre-inoculated on Day 0 with a synthetic community (SynCom, purple), its components (*Pantoea;* green, *Pseudomonas;* violet), *Pss* (blue), *Ea* (pink), or a MgCl_2_ control (yellow). (C) Flowers were then challenged with *Ea* on Day 1.5. (D) Flowers challenged with *Pss* on Day 1.5. Lines show treatment disease score means and error bars show standard error.

To further identify candidate bacterial taxa potentially antagonistic to *Ea* in the pear blossom microbiome, we examined differential abundance patterns between co-occurring ASVs and the dominant putative *Ea* ASV (ASV1) in *Ea*-positive samples (Fig. 7B). Several genera exhibited strong negative correlations with ASV1, most notably *Pantoea* and *Pseudomonas*, which were also among the most abundant taxa across samples. Additional negatively correlated genera included *Massilia* and other *Erwinia* lineages, suggesting that both phylogenetically related and unrelated taxa may limit *Ea* success within blossoms (Supplemental Table 2). When we ran a similar analysis with our putative *Pss* ASV (ASV7), the only negatively correlated taxon was *Erwinia* (p= 5.01 x 10^-6^), likely due to the strong dominance of Erwinia reducing the relative abundance and detectable co-variation of other taxa.

Based on these patterns, we selected a subset of negatively correlated genera for experimental testing using a well-characterized synthetic community (SynCom) derived from the tomato phyllosphere (Mehlferber et al., 2023). This SynCom includes representative strains of *Pantoea, Pseudomonas, Massilia*, and *Erwinia.* Using the 1.5-day priority-effect assay at 28°C, we inoculated detached pear blossoms on Day 0 with either the full SynCom, individual SynCom components (*Pantoea* or *Pseudomonas*), or buffer control, followed by challenge inoculation with either *Ea* or *Pss* on Day 1.5 (Fig. 7C-D). The primary pathogen-specific analyses and main-text figures were restricted to flowers challenged with the focal pathogen on Day 1.5. Flowers receiving MgCl_2_ instead of a pathogen on Day 1.5 were included in the complete factorial analyses presented in Appendix S1: Fig. S6B.

When flowers were challenged with *Ea* on Day 1.5, disease outcomes were strongly shaped by the identity of the Day 0 treatment (Fig. 7C; F = 17.92, p = 4.31 × 10^-8^). Post-hoc Tukey HSD tests revealed that both the SynCom and *Pantoea* significantly reduced disease severity relative to the MgCl_2_ control. Flowers pre-inoculated with the SynCom exhibited lower disease scores than MgCl_2_-treated flowers (difference = −0.385, p = 0.019), and flowers pre-inoculated with *Pantoea* showed an even stronger reduction in disease severity relative to MgCl_2_ (difference = −0.525, p = 0.00074). In contrast, *Pseudomonas* pre-inoculation did not significantly differ from the MgCl_2_ control (difference = −0.123, p = 0.83). These results indicate that specific members of the negatively correlated community, particularly *Pantoea* and the full SynCom, confer protection against *Ea* beyond baseline disease levels observed in buffer-treated flowers.

When flowers were challenged with *Pss* on Day 1.5, disease outcomes were again significantly affected by the Day 0 treatment, though protective effects were more limited (Fig. 7C; F = 7.62, p = 0.00016). Post-hoc Tukey tests demonstrated that flowers pre-inoculated with *Pantoea* exhibited reduced disease severity relative to the MgCl_2_ control, but the contrast was not statistically significant (difference = −0.306, p = 0.10). Similarly, pre-inoculation with the SynCom did not significantly reduce disease relative to MgCl_2_ (difference = −0.156, p = 0.69). *Pseudomonas* pre-inoculation likewise showed no significant effect relative to MgCl_2_ (difference = 0.131, p = 0.81). Together, these results indicate that while early-arriving community members strongly suppress *Ea*-driven disease, their capacity to reduce *Pss*-driven disease relative to baseline buffer controls is weak and inconsistent.

## Discussion

Multi-pathogen exposure is ubiquitous in plant systems, yet bacterial-bacterial co-infection ecology remains poorly characterized compared to fungal and viral systems (Bass et al. 2019). We recently documented the first description of blossom blight caused by *Pss* in an urban tree host (*Pyrus calleryana*) (Holtappels et al. 2023) The present study extends this work by providing new evidence that the causal agents of fire blight, *Ea,* and blossom blight, *Pss,* co-occur within the same host population and can be detected within the same samples across multiple years. This system thus offered us a tractable model to explore when and how these two pathogens interact in nature and to disentangle the abiotic and biotic drivers of disease. Despite frequent co-occurrence, we found that pathogen abundances were not correlated in the field, indicating that disease severity and pathogen dynamics cannot be explained by simple pairwise interactions. Instead, these results support a pathobiome or “health triangle” framework, in which disease emerges from the combined effects of environment, host phenology, and the broader microbial community rather than from individual pathogens acting in isolation (Vayssier-Taussat *et al*. 2014, Leveau 2024).

Distinct thermal and seasonal niches appear to be a major organizing force in this system, with *Pss* dominating early-season, cooler conditions and *Ea* increasing later in the season under warmer conditions. This abiotic niche partitioning helps explain weak co-occurrence patterns in the field, as the two pathogens are rarely maximally active under the same environmental conditions. In addition, the negative association between precipitation and *Ea* abundance is likely due to Berkeley’s seasonal climate, where rainfall was concentrated in cooler early-season sampling periods while *Ea* increased later under warmer conditions. Thus, precipitation likely captured seasonal covariance rather than a suppressive effect of rain. This interpretation is consistent with rain-event analyses, where *Erwinia* increased during and after rain, and with fire blight literature showing that moisture, including rain, humidity, and dew, can promote *Ea* infection under favorable temperature conditions (Beer 1977, Smith and Pusey 2011, Santander et al. 2022).

The De Wit replacement-series assay further supported the idea that strong direct pairwise effects do not fully explain field patterns. Although mixed inoculations produced elevated total bacterial yield, final population sizes of individual pathogens largely followed monoculture-based expectations, suggesting that simultaneous co-inoculation did not generate strong reciprocal suppression or facilitation.

Together, the field and experimental data suggest that *Ea* and *Pss* can co-occur primarily through niche differentiation rather than persistent antagonism or facilitation. Priority-effect experiments revealed that arrival order can alter disease outcomes, but only within specific temporal and thermal windows. When sufficient time elapsed between inoculations, disease severity was determined almost entirely by the first colonist, consistent with niche pre-emption or host-state modification. In contrast, short delays between inoculations under warmer conditions allowed limited but asymmetric interactions, with *Ea* partially suppressing *Pss*-driven disease when arriving shortly after *Pss*. These findings link field-observed temporal succession to experimentally measurable effects, demonstrating that abiotic context governs when pathogen-pathogen interactions become relevant for disease outcomes.

Beyond pathogen-pathogen interactions, the resident microbiome significantly modified disease outcomes, particularly for *Ea*. Synthetic communities and *Pantoea* pre-inoculation significantly reduced *Ea-*driven disease relative to buffer controls, consistent with microbiome-mediated protection observed in other plant systems (Berg and Koskella 2018, Vogel *et al*. 2021). In contrast, comparable protection against *Pss* was weak or absent, indicating that microbiome effects are pathogen-specific rather than universally suppressive.

These asymmetries suggest that *Ea* may be more sensitive to early microbial competition or interference during bloom, whereas *Pss* may be more resilient due to its flexible lifestyle or differing infection strategies (Xin *et al*. 2018). While field correlations provided a useful framework for identifying candidate protective taxa, experimental validation revealed that only a subset confer functional disease suppression. Collectively, these results emphasize that disease in multi-pathogen tree systems is structured by a hierarchy of abiotic filtering, arrival order, and microbiome context, with important implications for predicting disease risk and developing microbiome-informed management strategies.

From an applied perspective, our results indicate that management of fire blight and blossom blight may benefit from considering multi-pathogen dynamics, abiotic drivers, and microbiome context, rather than treating each pathogen in isolation. Consistent with existing fire blight models such as CougarBlight (Lightner and Steinerb 1992, Smith and Pusey 2011), interventions targeting *Ea* are likely to be most effective when aligned with periods that combine warm temperatures, susceptible hosts, high bacterial populations, and wetness from rain, humidity, or dew (van der Zwet *et al*. 2012, Santander *et al*. 2022). Our findings further suggest that early-season *Pss* infections and resident floral microbiota may influence subsequent disease outcomes, and that microbiome-based approaches, such as the use of protective commensals, will need to be tailored to local climate regimes and pathogen communities to be effective (Berg and Koskella 2018).

Several limitations of this study highlight directions for future work. First, our qPCR-based field surveys do not resolve strain-level diversity within *Ea*, *Pss*, or the broader *P. syringae* species complex, despite the potential for strain-specific differences in virulence, thermal responses, and interaction traits (Lindeberg et al. 2012, McNally et al. 2016, Stevens et al. 2021). Genomic and transcriptomic analyses of isolates collected across seasons and infection contexts would help clarify the functional and evolutionary basis of the interactions observed here. Second, our field data derive from a single urban tree population, and extending this work across host genotypes, orchard systems, and geographic regions will be necessary to assess the generality of the observed thermal and temporal niche partitioning. Similarly, higher-resolution spatial sampling within flowers could reveal finer-scale niche differentiation and spatially explicit priority effects.

Finally, while our SynCom experiments demonstrate that resident microbiota can modulate disease outcomes, they represent a simplified approximation of natural floral communities. Future work manipulating community composition, diversity, and functional traits, and pairing these assays with direct measurements of pathogen growth and host responses, will be essential for identifying the mechanisms underlying microbiome-mediated protection. Together, our results show that disease ecology in Callery pear emerges from a hierarchy of interacting processes: abiotic filtering, arrival order, and microbiome context, linking field-scale temporal patterns to mechanistic outcomes at the level of individual flowers. Understanding how these processes interact will be critical for predicting and managing plant disease under changing environmental and microbial conditions.

## Acknowledgements

This work resulted from a long-term sampling effort by the “Pear Team,” including: Sydney Abelson, Sara Amare, Callie Cuff, Emily Dewald-Wang, Jonathan Giller, Ting Guo, Norah Hom, Ananya Jain, Ashley Kaya, Alina Lee, George Rickus, Eunjung Roh, Madeline Svab, Alexis Tan, and Hallie Yamamura. The authors would also like to thank Prof. S.E. Lindow for his input and guidance on the project. This research was funded by a NSF and USDA/NIFA Career Award (NSF # 1942881, USDA/NIFA # 1024053). B.K. is a Chan Zuckerburg San Francisco BioHub investigator.

## AI disclosure statement

The authors acknowledge the use of Claude Sonnet 5.5 (Anthropic) and ChatGPT-5.6 (OpenAI) under full human supervision. This tool was delegated strictly to assist with code review and manuscript proofreading. All AI-assisted outputs were reviewed by the authors. The authors drafted and revised the manuscript, retain full responsibility for the final outcomes, and state that no AI tools bear authorship.

## Author contributions

KUW, DH, and BK initiated the study. The experiments were designed by KUW, DH, EM, DZJ, SN, TAC, and BK, and was carried out by KUW, DH, EM, DZJ, SN, and TAC. Sequencing was carried out by DH, EM, SN, and TAC. qPCR and ecological modeling was performed by KUW and DH. Bacterial competition experiments were carried out by KUW, DH, and DZJ. KUW, DH, and BK wrote the initial manuscript, and all authors contributed to editing.

