## Supplemental materials for "The influence of biotic and abiotic drivers on the disease ecology of a dual-pathogen system in Callery Pear"

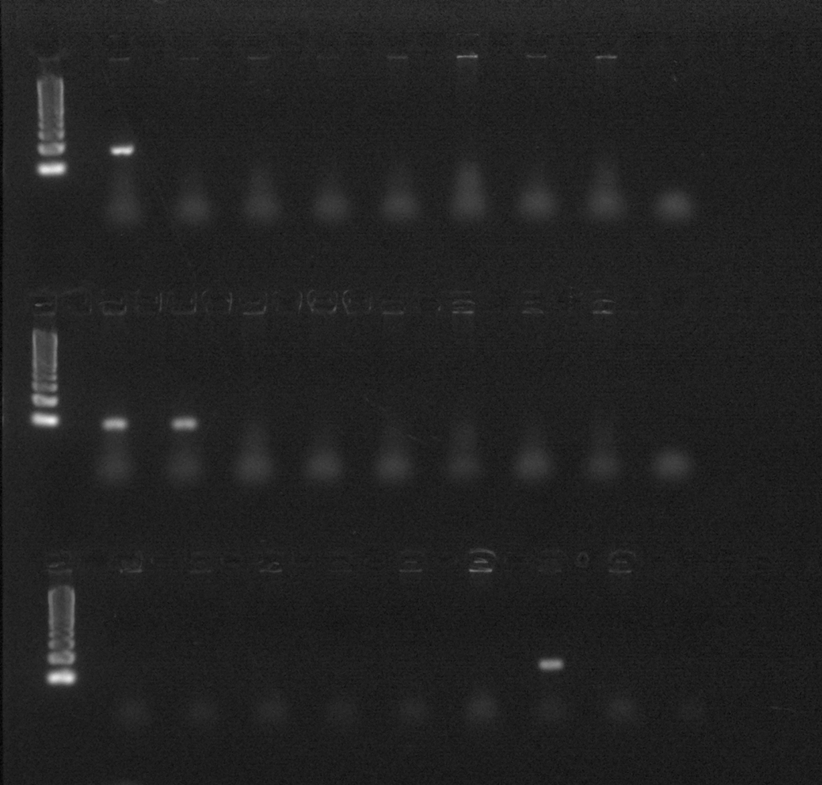

**Figure S1.** Primer validation.

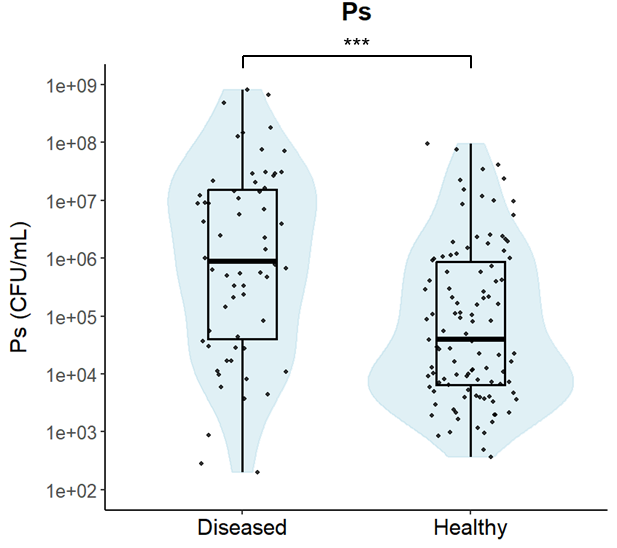

**Figure S2.** Ps abundance (Log CFU/mL) in diseased and healthy samples via qPCR for samples. Violin plots show the data distribution, boxes represent 25-75% of data, and bars represent 10-90% of data.

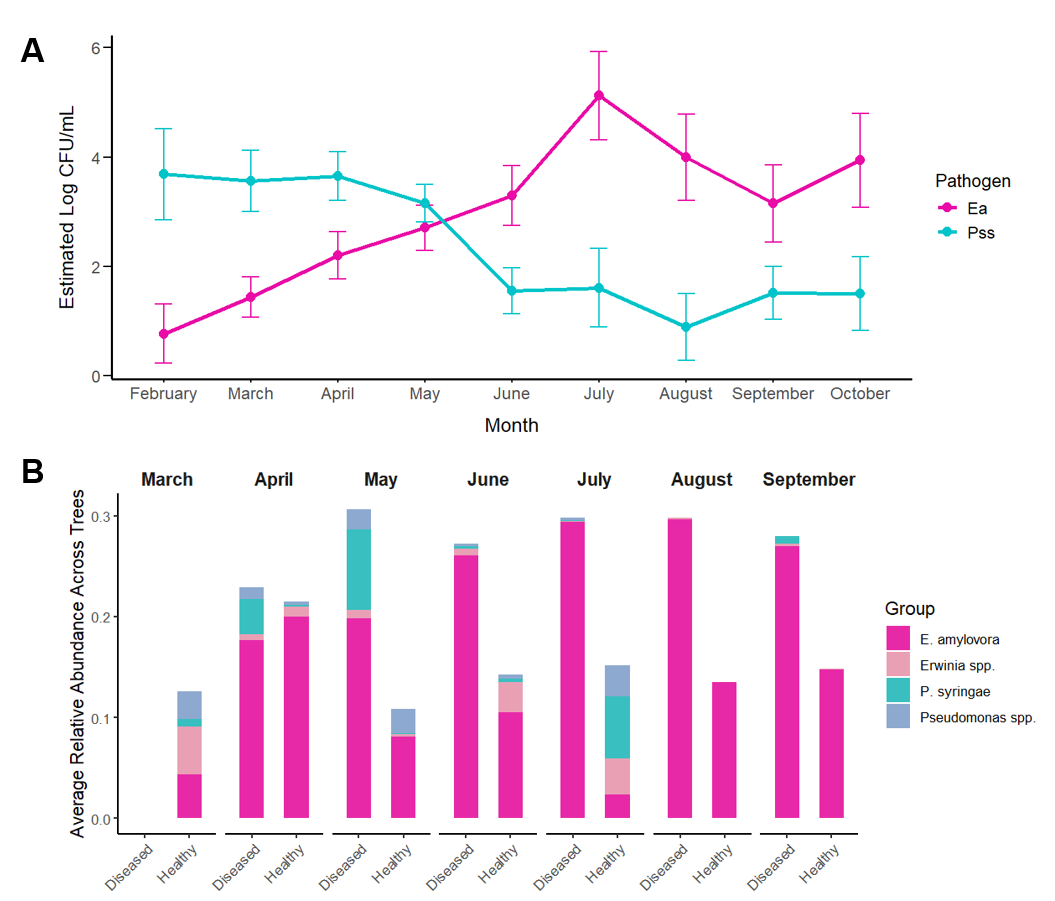

**Figure S3.** (A) Temporal trends of *Pss* (blue) and *Ea* (pink) mean abundance (Log CFU/mL) from February to October as determined by qPCR. Error bars represent standard error. (B) Relative abundance of putative *Ea, Erwinia spp., Pss, and Pseudomonas spp.* ASVs based on 16S rRNA sequencing grouped by month and disease status from March to September.

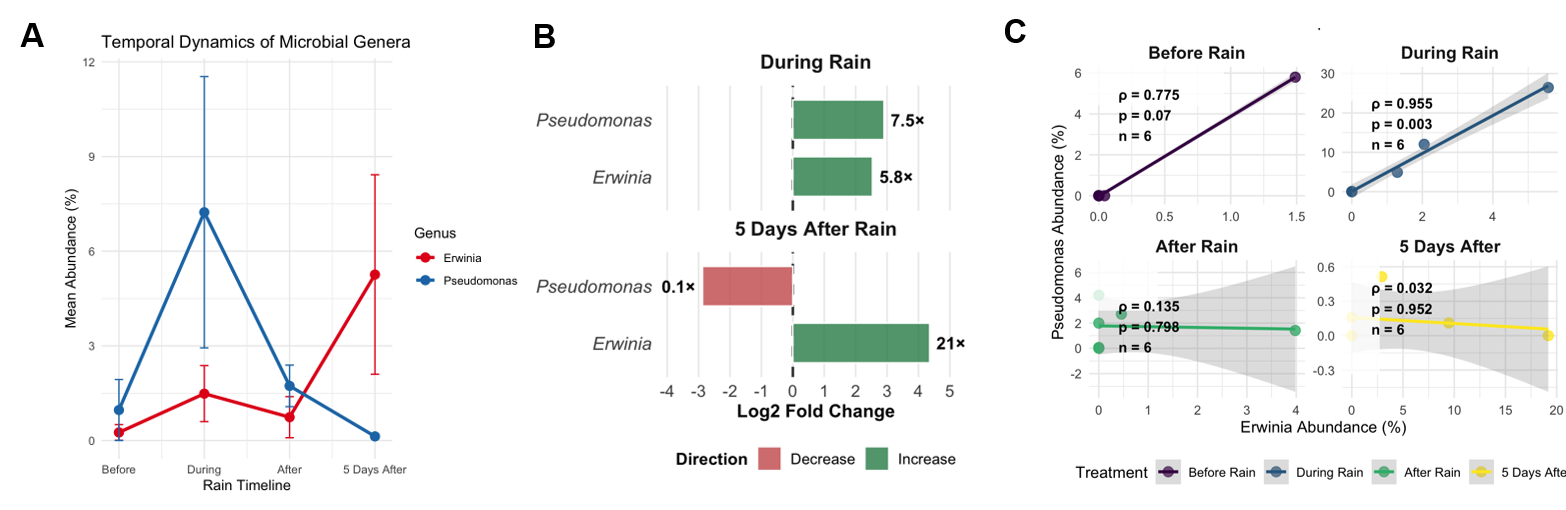

**Figure S4.** (A) Temporal dynamics of the relative abundance of *Pseudomonas* (blue) and *Erwinia* (red) over four discrete time points in respect to rain (before, during, after and 5 days after rain). Error bars represent the standard error on the data. (B). Log2 fold change of relative abundance of *Pseudomonas* and *Erwinia* during rain (top) and five days after rain (bottom). The increase (green) and decrease (red) of relative abundance is shown as the log2 fold change compared to the abundance of each genus before rain. Labels indicate the fold change. (C) Correlation between the abundance of *Erwinia* and *Pseudomonas* before (black), during (blue), after (green) and 5 days after rain (yellow). Each panel is accompanied by the statistics rho, p-value, and number of samples).

To further unravel the ecological impact of rain on the interaction between *Erwinia* and *Pseudomonas,* we sampled pear trees in four intervals relative to a rain event: the day before, day of, day after, and five days after rain. Through a shotgun metagenomics approach followed by a MetaPhlAn analysis to classify reads according to bacterial genus, we did not find a main significant effect of rain on the individual abundance of *Erwinia* and *Pseudomonas* (ANOPA: *Erwinia* P-value = 0.258 and *Pseudomonas* P-value = 0.149). However, we did observe large effect sizes for both genera (eta2 = 0.315 and 0.220, respectively). Our interaction analysis revealed a significant effect of rain x *Erwinia* interaction effect of *Pseudomonas* abundance (two-way ANOPA P-value = 0.010, eta2 = 0.268) suggesting that rain fundamentally impacts microbial community dynamics. This pattern coincided with abundance shifts in which both genera increased synchronously during rain (*Erwinia:* from 0.26% to 1.49% and *Pseudomonas* from 0.97% to 7.24%), followed by a competitive exclusion of *Pseudomonas* by *Erwinia* five days post rain where *Erwinia* peaked abundance (5.26%) and *Pseudomonas* declined to minimal levels (0.13%) (Fig. 5C-D).

A correlation analysis further demonstrated distinct temporal patterns in the relationship between the two genera with associations before rain (rho = 0.775, P-value = 0.071) and a strong positive correlation during rain (rho = 0.955, P-value = 0.003). This correlation broke down the day after and five days after rain (rho = 0.135, P-value = 0.798 and rho = 0.032 and P-value = 0.952, respectively) (Fig. 5E). These results suggest that rain causes a bloom of bacterial growth the day of rain, both in the case of *Erwinia* and *Pseudomonas,* and is followed by shifts in abundance following the rain event.

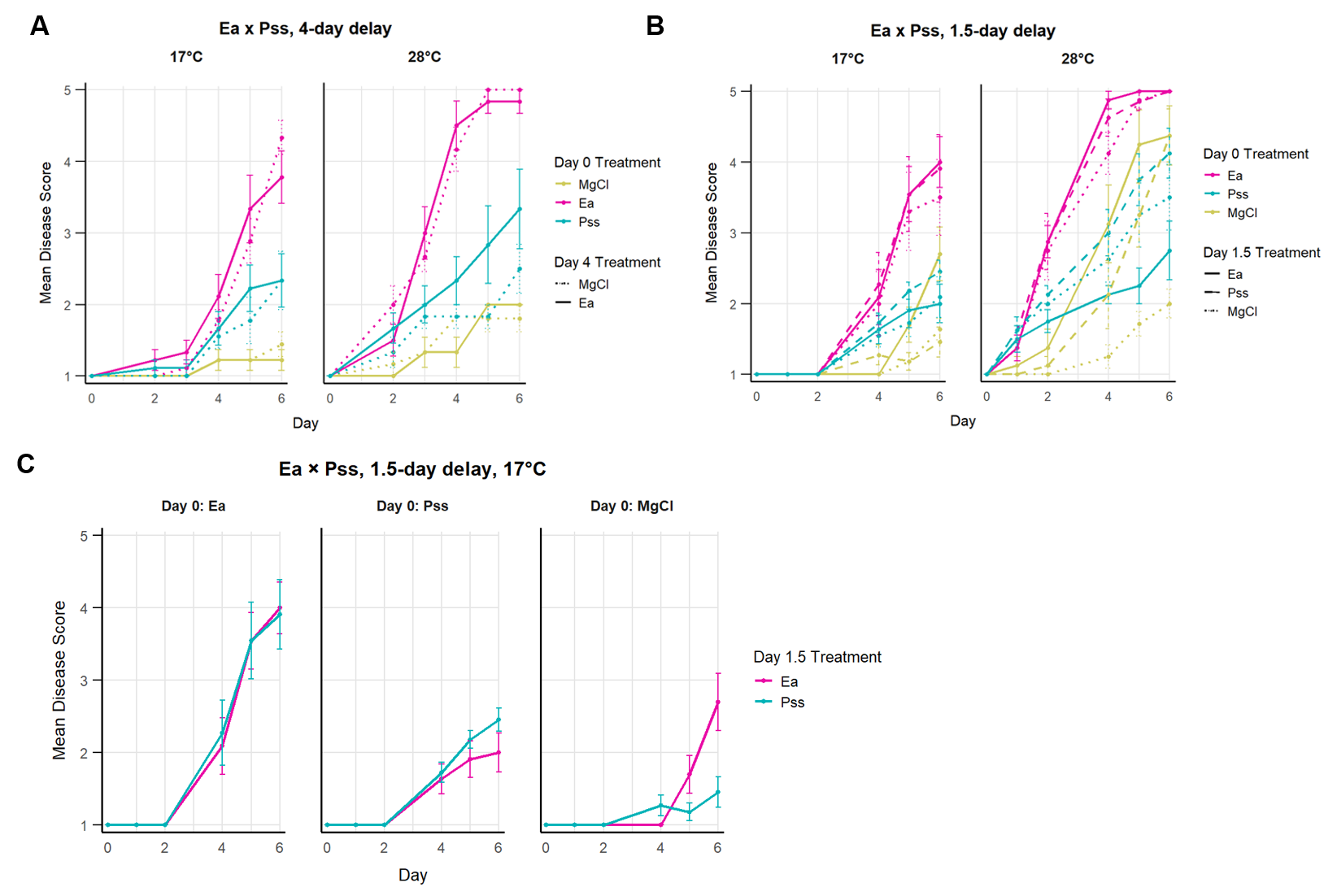

**Figure S5.** (A, B) Expanded disease progression plots of *Ea-Pss* priority effects including Day 1.5 MgCl_2_ controls. Mean disease score (1-5 scale) in detached blossoms at 17°C (left) or 28°C (right), inoculated initially with *Ea* (Pink), *Pss* (blue), or MgCl₂ buffer (yellow). Flowers were then treated (A) 4 days later or (B) 1.5 days later with *Ea* (solid lines), *Pss* (dashed lines), or MgCl₂ (dotted lines) Lines represent the mean disease progression for each inoculation treatment, with error bars showing standard error. (C) Subset of 17°C data from S5B with plots separated by Day 0 treatment, followed with a 1.5-day inoculation of *Ea* (pink) or *Pss* (blue).

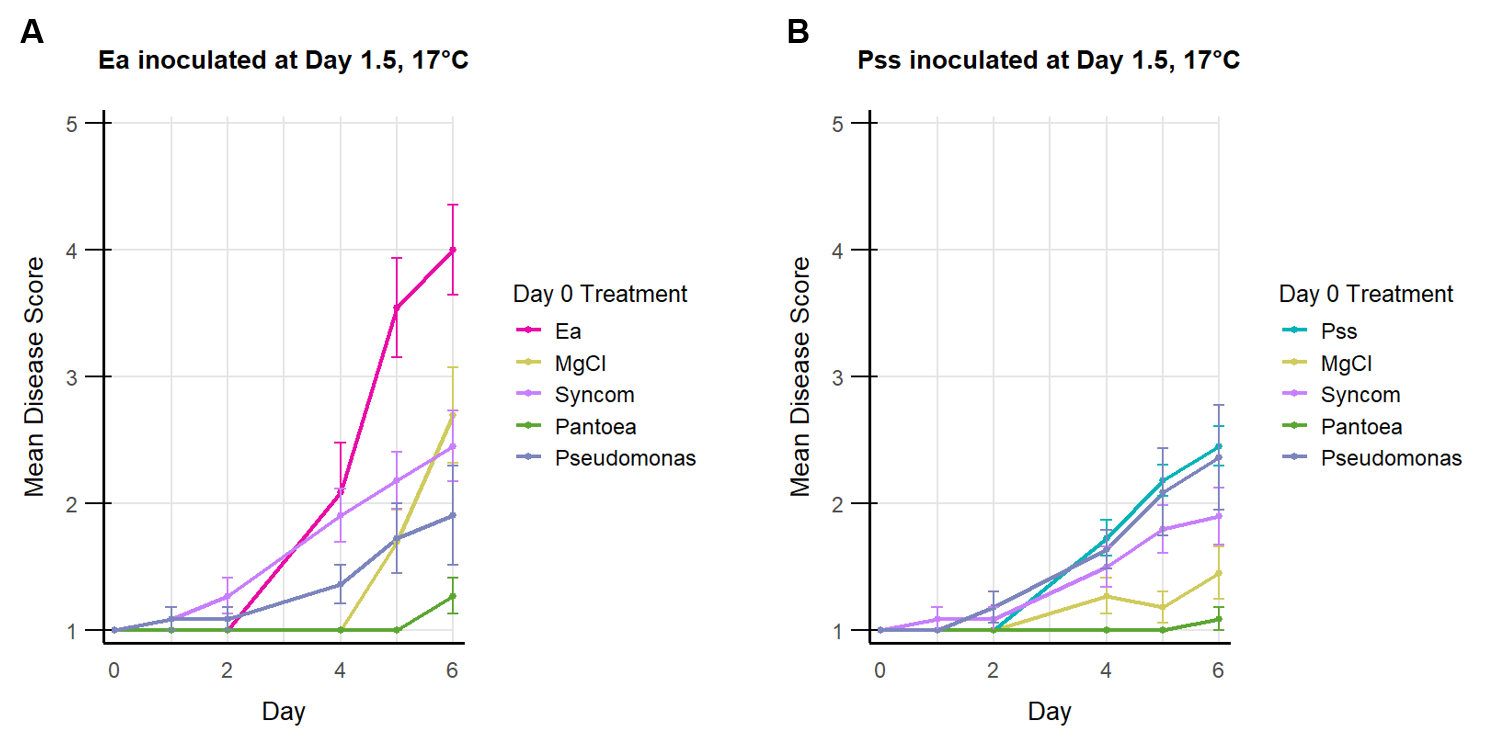

**Figure S6.** Mean disease score (1-5 scale) over six days in detached flowers at 17°C. Flowers were pre-inoculated on Day 0 with a synthetic community (SynCom, purple), its components (*Pantoea;* green, *Pseudomonas;* violet), *Pss* (blue), *Ea* (pink), or a MgCl₂ control (yellow). (A) *Ea*. Flowers were then challenged with *Ea* on Day 1.5. (B) *Pss*. Flowers were pre-inoculated on Day 0 and then challenged with *Pss* (solid lines) on Day 1.5. Lines represent the mean disease progression for each inoculation treatment, and error bars show standard error.

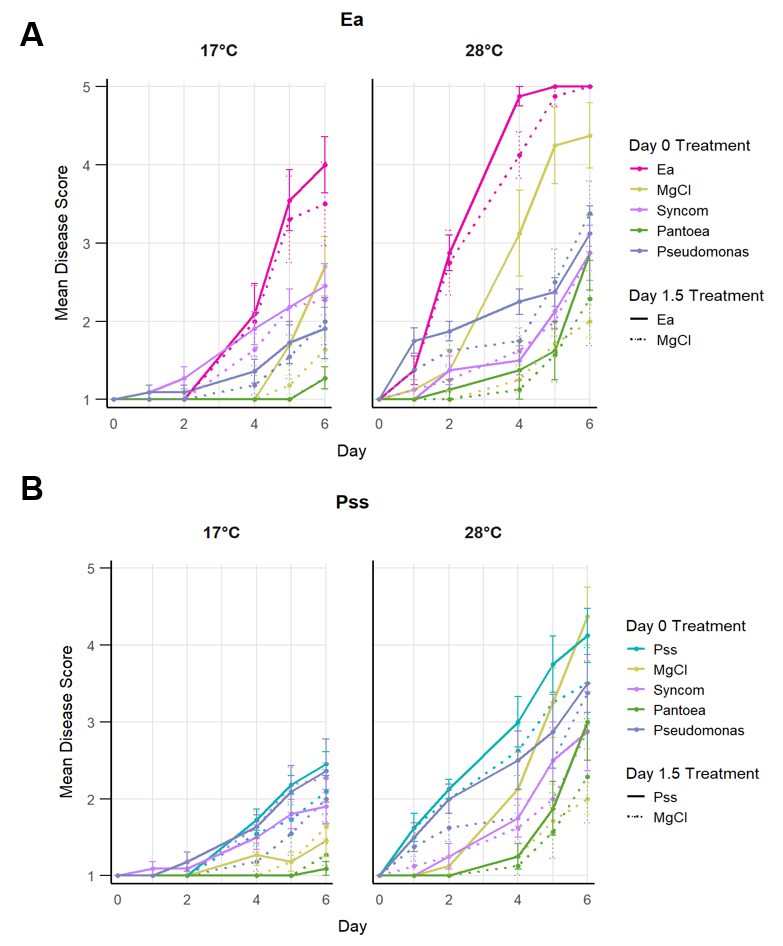

**Figure S7.** Expanded disease progression plots including Day 1.5 MgCl_2_ controls. Mean disease score (1-5 scale) over six days in detached flowers held at 17°C (left) or 28°C (right). Flowers were pre-inoculated on Day 0 with a synthetic community (SynCom, purple), its components (*Pantoea;* green, *Pseudomonas;* violet), *Pss* (blue), *Ea* (pink), or a MgCl₂ control (yellow). Dotted lines represent the ... → MgCl₂ controls. (A) *Ea*. Flowers were then challenged with *Ea* (solid lines) on Day 1.5. (B) *Pss*. Flowers were pre-inoculated on Day 0 and then challenged with *Pss* (solid lines) on Day 1.5. Lines represent the mean disease progression for each inoculation treatment, and error bars show standard error.

For Ea (Fig. S7A), Two-way ANOVA detected significant effects of the Day 0 treatment (F = 51.39, p < 2 × 10^-16^) and the Day 1.5 treatment (F = 5.90, p = 0.0038), with a marginal interaction between them (F = 1.96, p = 0.059). For Pss (Fig. S7B), Two-way ANOVA revealed significant effects of the Day 0 treatment (F = 16.97, p = 1.02 × 10^-10^), the Day 1.5 treatment (F = 4.34, p = 0.0155), and a significant interaction between them (F = 2.96, p = 0.0051).
